# Tyrosine transport links cellular iron economy to ferrosome biogenesis in *Clostridioides difficile*

**DOI:** 10.64898/2026.12.14.773863

**Authors:** Dongmei Wu, Yixuan Liu, Michelle Yoon, Kristina M. Ferrara, Zhipu Duan, Hualiang Pi

## Abstract

Iron is essential for bacterial metabolism, yet how nutrient availability shapes cellular iron homeostasis and iron-storage organelle biogenesis remains poorly understood. Here, we identified two adjacent ABC transporters associated with ferrosomes in *Clostridioides difficile* and established their tyrosine specificity through genetic and targeted metabolomic analyses. Comparative genomic analysis revealed an enrichment of tyrosine transport systems among ferrosome-encoding species. Proteomic and protease-accessibility analyses supported transporter association with ferrosomes and defined their membrane topology. Loss of tyrosine transport enhanced resistance to iron deprivation, a phenotype rescued by iron but not other metals. Tyrosine transporter inactivation increased FezAB abundance and promoted ferrosome formation, while reducing total and labile intracellular iron and the abundance of multiple iron-dependent proteins, consistent with metabolic remodeling that may reduce cellular iron demand. The enhanced resistance to iron deprivation was not attributable to loss of *hpdBCA*, which encodes the iron-dependent pathway for tyrosine-derived *p*-cresol production. Genetic interaction analysis further demonstrated that ferrosomes contribute in part to the enhanced resistance to iron deprivation. Finally, loss of tyrosine transport attenuated *C. difficile* in a murine infection model. Together, these findings uncover a previously unrecognized link between tyrosine metabolism, cellular iron economy, and ferrosome biogenesis, linking nutrient transport to bacterial adaptation and infection.

## Introduction

Iron is an essential micronutrient for bacteria, serving as a cofactor in enzymes involved in energy metabolism, redox reactions, and other fundamental cellular processes^1^. However, iron availability varies across environments, and excess intracellular iron can promote the formation of damaging reactive oxygen species^2,3^. Bacteria must therefore balance iron acquisition, utilization, and storage to maintain iron homeostasis under fluctuating conditions. These demands are particularly relevant to *Clostridioides difficile*, a major cause of healthcare-associated diarrhea that can cause severe colitis and life-threatening disease^4^. Infection typically follows antibiotic-induced disruption of the gut microbiota, exposing the pathogen to a changing nutrient environment^5^. During infection, the host restricts microbial access to essential nutrients and metals through nutritional immunity, including iron sequestration by host proteins such as calprotectin^6–8^. Successful colonization therefore requires *C. difficile* to adapt its physiology to host-imposed iron limitation. Although iron acquisition and iron-responsive regulation have been well studied in *C. difficile*^9–11^, how iron storage in intracellular organelles such as ferrosomes is coordinated with cellular iron homeostasis remains poorly understood.

Ferrosomes are membrane-bound, iron-biomineralizing organelles that compartmentalize and store iron and have recently been discovered in several anaerobic bacteria, including both environmental and pathogenic species^12,13^. These organelles promote adaptation to iron limitation under anaerobic conditions^13,14^ and enable *C. difficile* to overcome calprotectin-mediated iron sequestration, contributing to bacterial colonization and survival during infection^12^. In *C. difficile*, ferrosome biogenesis is tightly regulated by iron availability: expression of the ferrosome operon (*fezXAB*) is repressed by ferric uptake regulator Fur under iron-replete conditions but strongly induced during iron limitation^12,15^. This response has been proposed to be anticipatory, preparing iron-starved cells to sequester iron when it becomes available and potentially establish intracellular iron reserves for subsequent periods of scarcity^12,15,16^. Whether ferrosome biogenesis is coordinated with cellular metabolic state and iron utilization, beyond its response to iron availability, remains unknown.

Notably, two ABC transporters encoded by adjacent operons were significantly enriched in ferrosome-associated fractions in our previous proteomic study of *C. difficile*^12^. These two systems share high sequence identity across their respective ABC components, suggesting that they may have arisen through gene duplication (Fig. 1). Although one transporter had previously been characterized as tyrosine-specific^17^, the substrate specificity of the second remained unknown. Tyrosine serves as a building block for protein synthesis and a substrate for specialized metabolic pathways. *C. difficile* is among the relatively few bacterial species capable of efficiently converting tyrosine to *p*-cresol through the iron-dependent HpdBCA pathway^18^. This antimicrobial metabolite selectively inhibits susceptible gut bacteria, particularly Gram-negative species, providing *C. difficile* with a competitive advantage in the intestinal environment^19,20^. Because tyrosine catabolism involves iron-dependent enzymes, changes in tyrosine transport and metabolism could influence cellular iron utilization and allocation. The association of these transporters with ferrosomes, together with the iron dependence of tyrosine catabolism, prompted us to investigate whether tyrosine transport connects amino acid metabolism with cellular iron homeostasis and ferrosome biogenesis. Whether these transporters influence iron homeostasis beyond their role in *p*-cresol production was unclear.

**Figure 1.**
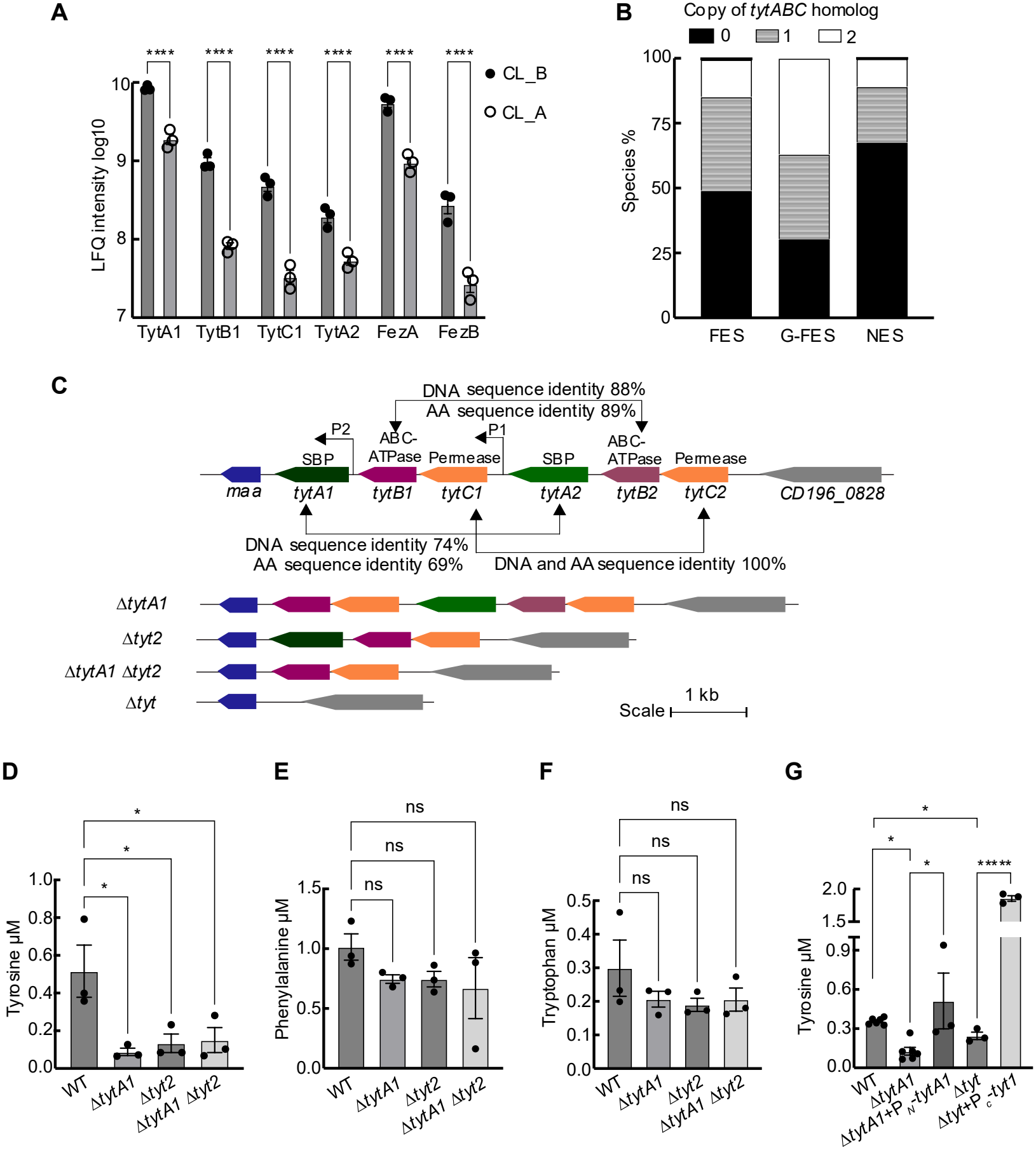
Two ferrosome-associated ABC transporters exhibit specificity for tyrosine transport. (A) Proteomics analysis of cell lysate collected before and after ferrosome isolation from *fur*::CT cells using liquid chromatography mass spectrometry (LC-MS). Data are shown as label-free quantification (LFQ) intensities. CL_A and CL_B denote the two sample groups. (B) Distribution of *tytABC* operon copy numbers among environmental and host-associated ferrosome-encoding species (FES, n = 222), gut-associated ferrosome-encoding species (G-FES, n=46), and non-ferrosome-encoding species (NFS, n = 715). The percentages of species carrying zero, one, two, or three copies of the TytABC homolog are shown in Table S3. (C) Genomic organization of the two tyrosine ABC transporter loci in *C. difficile* CD196 and schematic diagrams of the corresponding deletion mutants. Transporter components include substrate-binding proteins (SBPs), ATP-binding proteins (ABC-ATPases), and membrane permeases. Sequence identities between corresponding proteins and nucleotide sequences are indicated. P1 and P2 denote the promoter region upstream of *tytC1 and tytA1*, respectively. Only the genes retained in each deletion mutant are shown, with the flanking genes indicated. AA: amino acid. Intracellular levels of tyrosine (D), phenylalanine (E), and tryptophan (F) in WT, Δ*tytA1*, Δ*tyt2*, and Δ*tytA1* Δ*tyt2* strains grown in TY medium. Amino acid levels were quantified by LC-MS and normalized to optical density. (G) Intracellular tyrosine levels in WT, Δ*tytA1*, Δ*tyt*, and the complemented strains. Δ*tytA1* was complemented *in trans* with *tytA1* under the control of its native promoter (P*N*), consisting of the 148 bp region upstream of *tytC1* (P1) combined with the 130 bp region upstream of *tytA1* (P2). The Δ*tyt* strain was complemented with a single copy of the *tytA1B1C1* (*tyt1*) operon cloned into a pDSW1728-based shuttle vector under the control of the *cwp2* promoter (P*c*). Data represent mean ± SD (n=3-6). Statistical significance was determined using two-tailed unpaired Student’s *t*-tests (A-B) and one-way ANOVA (D-G). ns, not significant; *P* < 0.05; \*\*\**P* < 0.0001.

In this study, we investigated the relationship between tyrosine transport and ferrosome biology in *C. difficile*. We characterized two ferrosome-associated tyrosine ABC transporters, examined their substrate specificity and membrane topology, and explored the evolutionary distribution of tyrosine transport systems in relation to ferrosomes. We further examined how tyrosine transport influences cellular iron homeostasis, ferrosome biogenesis, and bacterial fitness under iron-limited conditions. Finally, we assessed the contribution of tyrosine transport to *C. difficile* infection in a murine model. Our work provides insight into how nutrient transport and metabolic processes intersect with bacterial iron-storage strategies and host adaptation.

## Results

### Ferrosome-associated ABC transporters are specific for tyrosine import

Our prior proteomic analysis of ferrosome-associated fractions identified FezA and FezB, which are required for ferrosome formation, as well as components of two ABC transporter systems (CD196_0822– 0825) that were significantly enriched in the ferrosome-associated fraction^12^ (Fig. 1A). In the *C. difficile* genome, the CD196_0822–0827 region encodes two adjacent ABC transporter systems whose corresponding components share high sequence identity, suggesting that these systems may have arisen through gene duplication (Fig. 1C). Comparative genomic analysis revealed that these transporter systems were more prevalent among ferrosome-encoding species than among non-ferrosome-encoding species (50.9% vs. 32.3%). This enrichment was particularly pronounced among gut-associated ferrosome-encoding species, 69.6% of which carried at least one copy of these ABC transporter systems (Fig. 1B, Fig. S1; Table S3).

The substrate binding protein CD196_0822 was previously reported to bind tyrosine^17^. Because most residues implicated in tyrosine binding are conserved in CD196_0825, we hypothesized that both transporter systems mediate tyrosine import. We designated the two systems Tyt1 (TytA1B1C1) and Tyt2 (TytA2B2C2) and generated *C. difficile* mutants carrying unmarked, in-frame deletions of the Tyt1 substrate binding protein gene CD196_0822 (Δ*tytA1*), the entire Tyt2 ABC transporter system CD196_0825-0827 (Δ*tyt2*), both corresponding regions (Δ*tytA1* Δ*tyt2*), or both complete ABC transporter operons (Δ*tyt1* Δ*tyt2*) using CRISPR–Cas9 (Fig. 1C). Inactivation of either transporter system or both systems significantly reduced intracellular tyrosine levels, while phenylalanine and tryptophan levels remained largely unchanged (Fig. 1D–F). Notably, the single- and double-system deletion mutants showed similar reductions in intracellular tyrosine, with levels approaching the same low baseline. Expression of *tytA1* or the complete *tyt1* operon in trans rescued the tyrosine-transport-deficient phenotype. Intracellular tyrosine levels in the complementation strains exceeded those in WT, particularly in cells carrying the full *tyt1* operon from the multicopy plasmid pDSW1728 (Fig. 1G). Together, these results establish that both transporter systems contribute to tyrosine import in *C. difficile*.

### Tyrosine ABC transporters adopt an efflux-compatible topology in the ferrosome membrane

The enrichment of tyrosine ABC transporters in ferrosome-associated fractions raised the question of their topology in the ferrosome membrane. We hypothesized that these transporters adopt an orientation compatible with tyrosine efflux from the ferrosome lumen to the cytoplasm. In this model, the substrate-binding protein TytA faces the ferrosome lumen, the ATP-binding component TytB faces the cytoplasm, and the membrane permease TytC spans the ferrosome membrane. To test this model, we performed a proteinase K protection assay using isolated ferrosomes. Proteins exposed on the cytoplasmic surface of the ferrosome membrane are accessible to proteinase K, whereas lumen-facing proteins are protected unless the vesicles are disrupted.

Ferrosomes were isolated from the Δ*fur* strain, which constitutively derepresses ferrosome production, with the ferrosome-deficient Δ*fur* Δ*fez* strain serving as a background control^14^. Transmission electron microscopy (TEM) confirmed the presence of electron-dense iron granules in the ferrosome fraction, with morphology and size comparable to those reported previously^12^ (Fig. S2). When isolated ferrosomes were treated with proteinase K alone, FezB was fully degraded, consistent with its previously established cytosolic orientation^14^. In contrast, TytA1 abundance decreased only slightly (Figs. 2A and S3), likely reflecting degradation of TytA1 associated with non-ferrosome membrane vesicles generated during sonication. Addition of 10% Triton X-100 during proteinase K treatment resulted in complete degradation of TytA1 (Figs. 2A and S3), indicating that its protection depended on intact ferrosome membranes and supporting a lumen-facing orientation. Consistent with these results, proteomic analysis showed that TytA1, TytA2, and TytC were retained following proteinase K treatment (Fig. 2B). Peptide-level analysis of TytA1 and TytA2 further supported their lumen-facing orientation (Fig. 2C-D). The N-terminal signal peptides (residues 1–23) were not detected for either protein following proteinase K treatment, whereas peptides spanning most of the mature substrate-binding domains (residues 46–340 in both proteins) were retained, with several exhibiting recovery comparable to or greater than that in the untreated control. Although recovery varied among individual peptides, the overall pattern indicates that the mature TytA1 and TytA2 proteins are largely protected from proteinase K, consistent with its localization within the ferrosome lumen. In contrast, only a few peptides were detected for the two identical membrane permeases, TytC1 and TytC2, as well as TytB2, limiting the assessment of their protease accessibility. Peptide-level analysis of TytB1, however, showed a consistent decrease following proteinase K treatment, with most detected peptides retaining only 20–30% of their untreated levels, consistent with its predicted cytosolic orientation (Fig. S4).

**Figure 2.**
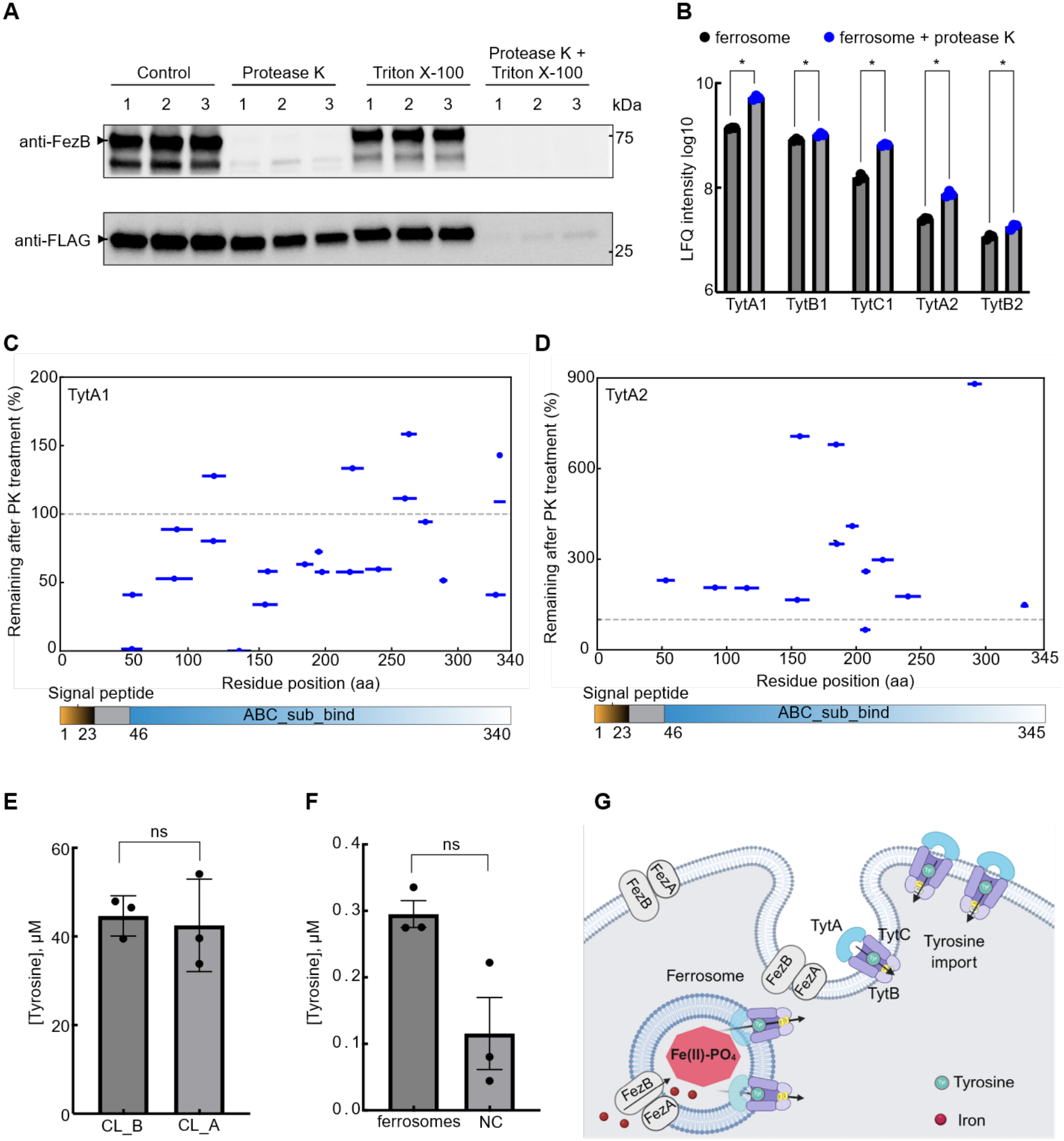
Tyrosine ABC transporters are associated with tyrosine exclusion from ferrosomes. (A) Proteinase K protection (PK) assay of isolated ferrosomes in the presence or absence of 10% Triton X-100. Ferrosomes were left untreated (Control), treated with proteinase K (20 μg/mL), treated with Triton X-100 (10%), or treated with both proteinase K and Triton X-100. FezB (∼76 kDa) and 3×FLAG-tagged TytA1 (∼36 kDa) were detected by Western blotting using anti-FezB and anti-FLAG antibodies, respectively. Loading controls and uncropped blots are provided in Figure S3. (B) Proteomics analysis of isolated ferrosomes before and after proteinase K treatment using LC-MS/MS. Label-free quantification (LFQ) intensities of the indicated tyrosine ABC transporter components are shown. (C-D) Peptide-level proteomic analysis of PK-treated TytA1 and TytA2 in isolated ferrosomes. The percentage of each protein-derived peptide remaining after PK treatment was calculated relative to the untreated control and plotted according to its position in the primary sequence. Gray bars indicate the unstructured tethers between the lipid anchor at Cys24 and the substrate-binding domain. (E-F) Tyrosine concentrations in cell lysates collected before (CL_B) and after ferrosome isolation (CL_A), isolated ferrosomes from *Δfur cells*, and the non-ferrosome control fraction from *Δfur Δfez* cells, as determined by LC-MS. Data are represented as mean ± SD (n=3). Statistical significance was determined by one-way ANOVA, \**P* < 0.05. (G) Proposed model illustrating how membrane invagination during ferrosome biogenesis establishes the topology of tyrosine ABC transporters in the ferrosome membrane. Membrane invagination results in TytA (substrate-binding protein) facing the ferrosome lumen, TytC (membrane permease) spanning the ferrosome membrane, and TytB (ABC ATPase) facing the cytosol. This topology is consistent with a model in which the transporters mediate tyrosine movement from the ferrosome lumen to the cytosol.

We next quantified tyrosine in different cellular fractions. Tyrosine levels did not differ significantly between whole-cell lysate (CL_B) and the cytoplasmic fraction obtained after ferrosome removal (CL_A) (Fig. 2E). Tyrosine levels in the ferrosome fraction were more than 100-fold lower than those in the cytoplasmic fraction and were indistinguishable from those in the non-ferrosome background control (Fig. 2E–F), suggesting that the residual signal largely reflects background contamination rather than ferrosome-associated tyrosine. Together, these data support a lumen-facing orientation of TytA1 and TytA2 and suggest that the ferrosome-associated Tyt systems may function in tyrosine efflux from the ferrosome lumen (Fig. 2G).

### Inactivation of tyrosine ABC transporters promotes ferrosome formation

Given the association of the Tyt1 and Tyt2 transporter systems with ferrosomes, we examined whether they contribute to ferrosome biogenesis under ferrosome-promoting conditions. These conditions involved two successive passages in iron-free chemically defined minimal medium (CDMM) followed by supplementation with 200 µM iron. Under these conditions, the Δ*tyt* mutant, lacking both tyrosine ABC transporter systems, formed significantly more ferrosomes than WT (Fig. 3A–C). This increase was accompanied by higher FezA and FezB protein abundance (Fig. 3D) and elevated *fezA* and *fezB* transcript levels (Fig. 3E). We next checked the effects of the tyrosine transporter deletion on ferrosome biogenesis in the Δ*fur* background, in which ferrosome-associated genes are constitutively derepressed and ferrosomes are overproduced and form large clusters^12,14^ (Fig. S5D). Surprisingly, deletion of the tyrosine transporters reduced FezA and FezB protein abundance in both whole-cell lysates and membrane fractions (Figs. S5A–C and S6). Consistent with these changes, the Δ*fur* Δ*tytA1* Δ*tyt2* mutant exhibited reduced individual ferrosome abundance, cluster number, and cluster area relative to the Δ*fur* strain (Fig. S5D–H). Together, these findings indicate that the effects of tyrosine transporter inactivation on ferrosome biogenesis depend on Fur status, suggesting that the relationship between tyrosine transport and ferrosome formation is coupled to the cellular iron-regulatory state.

**Figure 3.**
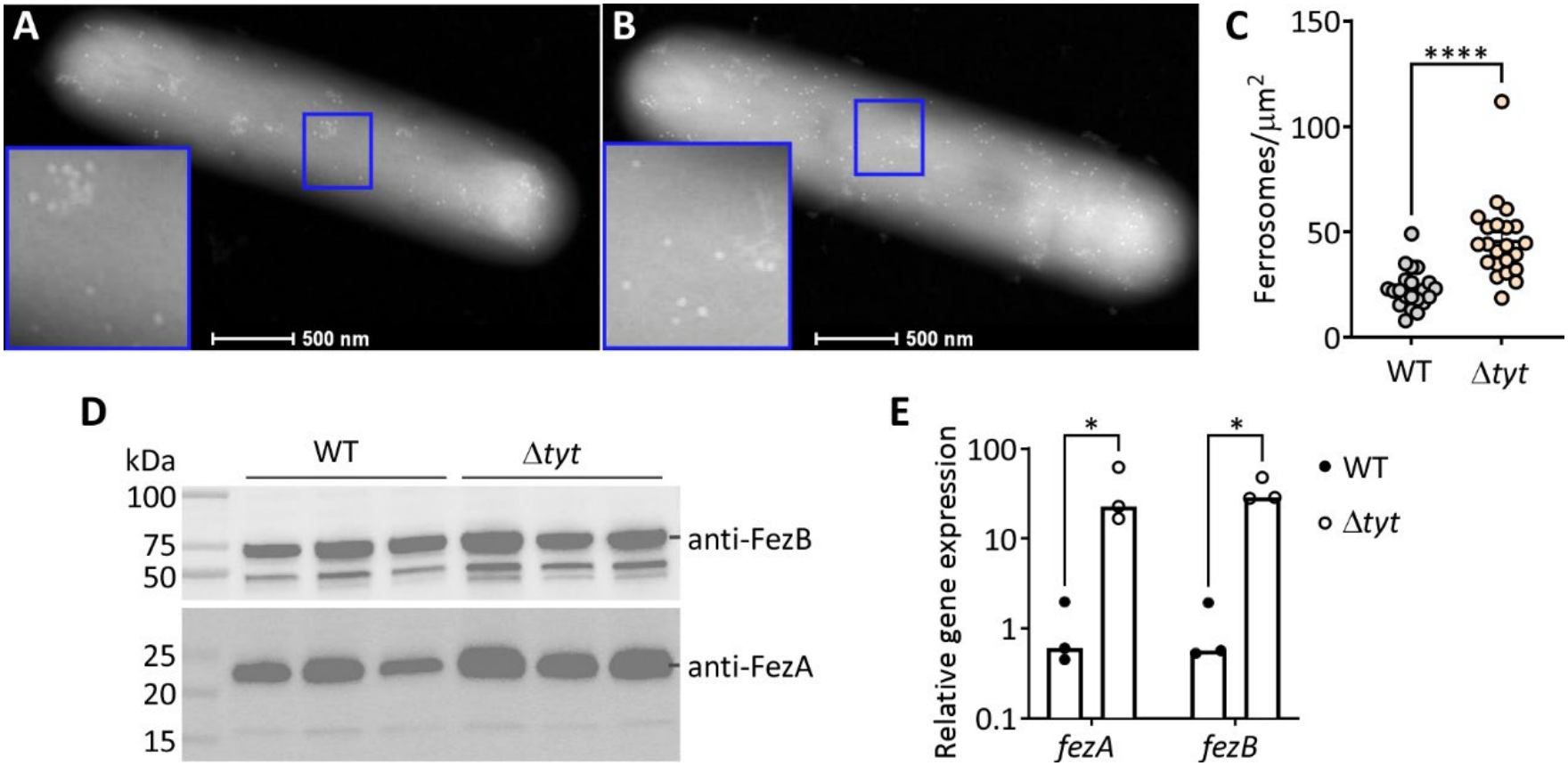
Disruption of tyrosine ABC transporters promotes ferrosome biogenesis. (A-B) Representative STEM images of ferrosomes in (A) WT and (B) Δ*tyt* strains. (C) Ferrosome abundance quantified as the number of ferrosomes per µm^2^. (D) Western blot analysis of FezA and FezB in membrane fractions from WT and *Δtyt* stains grown in iron-free CDMM. (E) Relative *fezA* and *fezB* transcript levels measured by qPCR in WT and Δ*tyt* strains grown in iron-free CDMM. Data are presented as mean ± SD. Statistical significance was determined by one-way ANOVA followed by Tukey’s multiple-comparison test. *P* < 0.05; \*\*\**P* < 0.0001.

### Loss of tyrosine transport confers resistance to iron deprivation

We next examined whether disrupting tyrosine transport alters cellular iron homeostasis and the response to iron deprivation. We monitored bacterial growth in complete CDMM containing 10 µM iron and under iron-deprivation conditions, using iron-free CDMM supplemented with 12.5 µM EDDHA, a membrane-impermeable iron chelator. In standard CDMM, WT and the Δ*tytA1*, Δ*tyt2,* and Δ*tytA1* Δ*tyt2* mutants exhibited similar growth kinetics (Fig. 4A). In contrast, under iron-deprivation conditions, all three mutants grew better than WT, with the Δ*tytA1* Δ*tyt2* double mutant exhibiting the greatest growth advantage (Fig. 4B). These results indicate that disruption of either tyrosine transporter confers increased resistance to iron deprivation, with a stronger effect when both systems are disrupted.

**Figure 4.**
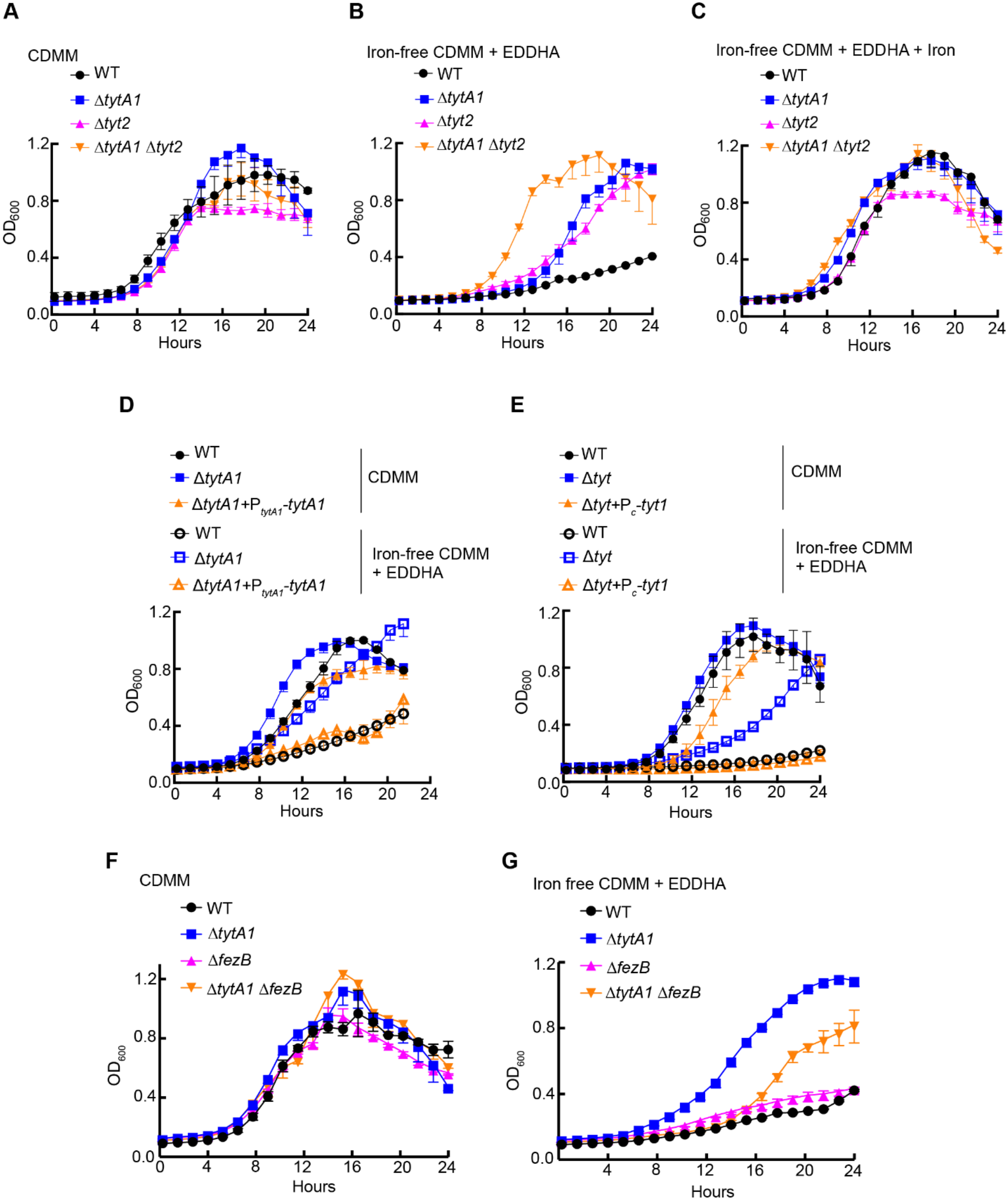
Tyrosine transport influences bacterial adaptation to iron limitation. (A–C) Growth kinetics of WT, Δ*tytA1*, Δ*tyt2*, and Δ*tytA1* Δ*tyt2* strains grown in (A) complete chemically defined minimum medium (CDMM) containing 10 µM FeSO4, (B) iron-free CDMM supplemented with 12.5 µM of the iron chelator EDDHA, and (C) EDDHA-conditioning CDMM supplemented with 50 µM FeSO4; (D) Growth kinetics of WT, Δ*tytA1* and the complemented strain Δ*tytA1* + P*tytA1-tytA1* grown in CDMM or iron-free CDMM supplemented with 12.5 µM EDDHA. Δ*tytA1* was complemented *in trans* using plasmid pDSW1728 expressing *tytA1* under its native promoter (P_*tytA1*_), comprising the 300-bp region upstream of *tytA1* in CD196 genome. (E) Growth kinetics of WT, Δ*tyt* and complemented strain Δ*tyt* + P_*c*_-*tyt1* grown in CDMM or iron-free CDMM supplemented with 12.5 µM EDDHA. (F–G) Growth kinetics of WT, Δ*tytA1*, Δ*fezB*, and Δ*tytA1* Δ*tyt2* strains grown in (F) complete CDMM or (G) iron-free CDMM supplemented with 12.5 µM EDDHA. Experiments were conducted at least twice independently with similar results. Data are presented as mean ± SEM (n =3). OD600, optical density at 600 nm.

To determine whether this phenotype was specific for iron availability, we supplemented iron-free CDMM medium with 50 µM of different transition metals, including iron, copper, and manganese. Only iron supplementation abolished the growth differences between WT and the transporter mutants, whereas copper and manganese had minimal effects (Figs. 4C and S7), supporting an iron-specific phenotype. Furthermore, expression of *tytA1* alone or the *tyt1* operon *in trans* restored sensitivity to iron deprivation in the Δ*tytA1* and Δ*tyt* mutants, respectively (Fig. 4D-E). Together, these findings demonstrate that tyrosine transport influences the ability of *C. difficile* to grow under iron-limited conditions.

To test whether ferrosomes contribute to the iron-deprivation resistance of Δ*tytA1*, we deleted *fezB*, which abolishes ferrosome formation^12^, in the Δ*tytA1* background. In complete CDMM, WT, Δ*tytA1*, Δ*fezB* and Δ*tytA1* Δ*fezB* grew similarly (Fig. 4F). Under iron deprivation, however, Δ*tytA1* Δ*fezB* was less resistant than Δ*tytA1* but remained more resistant than WT (Fig. 4G), indicating that ferrosomes partially contribute to the enhanced iron-deprivation resistance of Δ*tytA1*. Consistent with this finding, the Δ*tyt* mutant exhibited increased ferrosome formation (Fig. 3A–C). Together, these findings reveal a functional link between tyrosine transport, ferrosome biogenesis, and bacterial adaptation to iron deprivation, with ferrosomes contributing in part to the enhanced resistance of tyrosine transporter mutants.

### Tyrosine transport deficiency remodels cellular iron homeostasis and metabolism

Tyrosine catabolism in *C. difficile* produces *p*-cresol, a membrane-damaging compound that inhibits neighboring bacteria^19,20^. The *p*-cresol-producing HpdBCA complex converts *p*-hydroxyphenylacetate (*p*-HPA) to *p*-cresol, and HpdB requires the Fe-S cluster-containing small subunit HpdA for activity^21^. We therefore hypothesized that impaired tyrosine transport alters tyrosine catabolism and iron utilization, potentially affecting cellular iron demand. To assess labile iron availability, we used streptonigrin (SN), a quinone antibiotic whose cytotoxicity depends on intracellular iron and whose sensitivity can serve as a proxy for labile iron availability^22^. Under iron-deprivation conditions, WT was strongly inhibited by SN, whereas the Δ*tyt* mutant exhibited significantly greater survival (Fig. 5A–B), consistent with reduced labile iron availability. This phenotype was accompanied by increased *fezA* and *fezB* expression in the Δ*tyt* mutant (Fig. 3E). A similar reduction in SN sensitivity was observed following transporter inactivation in the Δ*fur* background, indicating that the altered SN-sensitivity phenotype persists independently of Fur (Fig. S8A–D).

**Figure 5.**
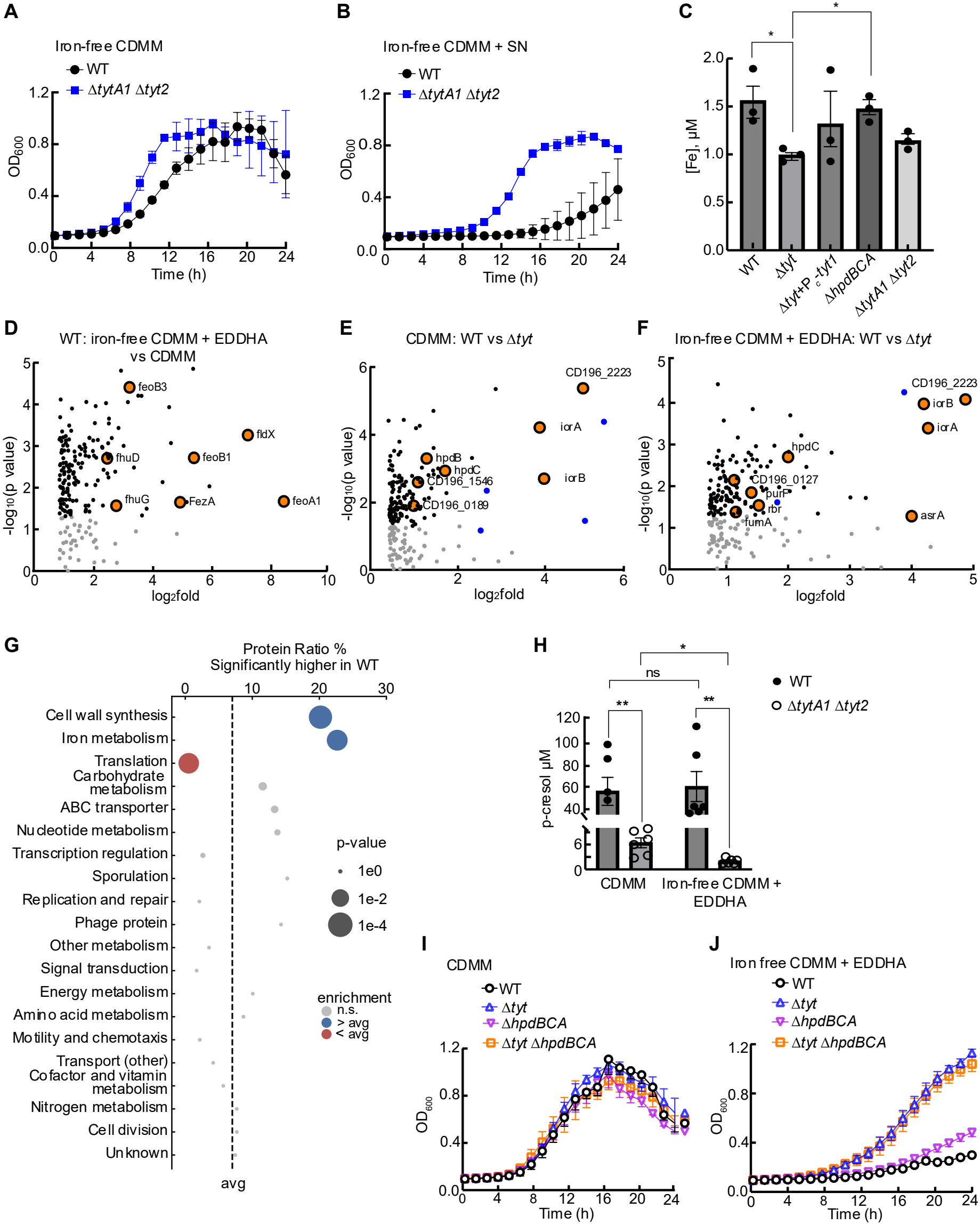
Tyrosine transporter inactivation remodels cellular iron homeostasis and metabolism. (A–B) Growth kinetics of WT and Δ*tytA1* Δ*tyt2* strains grown in iron-free CDMM (A) or iron-free CDMM supplemented with 0.05 µg/mL streptonigrin (SN) (B). (C) Intracellular iron concentrations in WT, Δ*tyt*, Δ*tyt* complemented with P_*c*_-*tyt1*, Δ*hpdBCA,* and Δ*tytA1* Δ*tyt2* strains grown overnight in CDMM, measured by inductively coupled plasma mass spectrometry (ICP-MS) and normalized to cell pellet mass. (D-F) Comparative proteomic analyses of *C. difficile* strains under different iron conditions. (D) Differential protein abundance in WT cells grown under iron-limiting conditions (iron-free CDMM supplemented with 12.5 μM EDDHA) relative to complete CDMM. (E–F) Differential protein abundance between WT and Δ*tyt* strains grown in complete CDMM (E) or under iron-limiting conditions (iron-free CDMM supplemented with 12.5 μM EDDHA) (F). Volcano plots show log2 fold changes in protein abundance and corresponding -log10(*P* value). Orange circles indicate selected iron acquisition and iron-responsive proteins, and blue labels indicate TytABC transporter components. Statistical significance was determined using two-tailed Welch’s *t*-tests (n = 3). (G) Enrichment analysis of manually curated functional categories among proteins significantly more abundant in WT than in Δ*tyt* under iron deprivation (iron-free CDMM supplemented with 12.5 μM EDDHA). The x-axis indicates the percentage of quantified proteins within each category that were significantly more abundant in WT (fold change > 1.5 and *P* < 0.05, Welch’s *t*-test). Dot size is proportional to −log₁₀ of the Bonferroni-adjusted *P* value from Fisher’s exact test. Dot color indicates significant enrichment (blue), significant depletion (red), or no significant enrichment or depletion (gray). The dashed line indicates the proteome-wide average (7.0%; 148 of 2,108 quantified proteins). (H) Extracellular *p*-cresol concentrations in culture supernatants of WT and Δ*tytA1* Δ*tyt2* strains grown in CDMM or iron-limited CDMM (iron-free CDMM supplemented with 12.5 μM EDDHA), measured by LC-MS and normalized to OD600. Statistical significance was determined by one-way ANOVA. (I) Growth kinetics of WT, Δ*tyt*, Δ*hpdBCA*, and Δ*tyt* Δ*hpdBCA* strains grown in CDMM or iron-limited CDMM (iron-free CDMM supplemented with 12.5 μM EDDHA). Data are presented as mean ± SD. Experiments were performed independently at least twice with similar results. For panels H and I, n = 3. *P* < 0.05. OD₆₀₀, optical density at 600 nm.

We next quantified total intracellular iron by inductively coupled plasma mass spectrometry (ICP-MS). The Δ*tyt* mutant contained significantly less intracellular iron than WT, and expression of the *tyt1* operon in trans restored iron levels (Fig. 5C). The Δ*tytA1* Δ*tyt2* mutant also showed a decrease in intracellular iron, although this difference did not reach statistical significance. To determine whether reduced *p*-cresol synthesis accounted for the altered iron levels, we generated a deletion of the *hpdBCA* gene cluster. Inactivation of this pathway resulted in only a modest decrease in intracellular iron (Fig. 5C), suggesting that impaired HpdBCA-dependent *p*-cresol synthesis does not fully explain the reduction in cellular iron observed in the transporter mutant.

To further investigate how tyrosine transport deficiency affects iron utilization, we compared the proteomes of WT and Δ*tyt* grown in complete CDMM or iron-free CDMM supplemented with 12.5 µM EDDHA. In WT, 2,129 proteins were identified, of which 274 were significantly upregulated under iron deprivation using thresholds of 1.5-fold change and *P* < 0.05. This response included strong induction of iron-acquisition and iron-starvation-associated proteins, including FeoA1 (351-fold), FldX (151-fold), FeoB1 (43-fold), FezA (31-fold), FeoB3 (9.5-fold), FhuG (6.9-fold), and FhuD (5.6-fold) (Fig. 5D), consistent with an established iron-starvation response^23^. The induction of these canonical iron-starvation proteins was broadly similar between WT and Δ*tyt* (Figs. 5D and S8E), indicating that the mutant retains a largely intact global response to iron limitation.

Comparison of WT and Δ*tyt* revealed substantial remodeling of iron-associated metabolism. Among iron-metabolism proteins, indolepyruvate:ferredoxin oxidoreductase components IorAB and CD196_2223 showed pronounced reductions in abundance in the mutant, with differences becoming more pronounced under iron deprivation (Figs. 5E–F). The *p*-cresol-producing HpdBCA pathway was also affected: HpdC abundance was significantly lower in Δ*tyt* under both growth conditions, whereas HpdB was significantly reduced only in complete CDMM; HpdA was not detected in the proteomic analysis (Figs. 5E–F and Table S4). To determine whether these changes reflected transcriptional regulation, we quantified the corresponding transcripts by qPCR. Under complete CDMM, *iorA*, *iorB*, and *CD196_2223* transcripts were modestly elevated in Δ*tyt* despite reduced protein abundance (Fig. S9D–F), suggesting discordant transcriptional and protein regulation. In contrast, transcripts of the *hpdBCA* genes were significantly reduced in the mutant (Fig. S9A–C). Under iron deprivation (iron-free CDMM supplemented with 12.5 µM EDDHA), *iorA*, *iorB*, and *CD196_2223* transcripts were markedly decreased in Δ*tyt*, whereas *hpdBCA* transcript levels were comparable between the mutant and WT (Fig. S9). These distinct transcriptional responses suggest that tyrosine transport deficiency affects amino acid catabolic pathways differently depending on iron availability.

To assess whether iron-metabolism proteins were disproportionately affected, we analyzed a manually curated set of iron-metabolism proteins in *C. difficile* (Table S6). Of the 61 proteins detected, 26 differed significantly between WT and Δ*tyt*, with 21 showing lower abundance in the mutant. Iron-metabolism proteins were significantly overrepresented among proteins altered in Δ*tyt* (odds ratio, 3.52; 95% confidence interval, 2.00–6.09; *p* = 9.9 × 10⁻⁶; Fig. 5G). This enrichment was observed under iron-limiting conditions but not in complete CDMM (Fig. S8I–J). The cell-wall-associated proteome was also reduced in Δ*tyt* under EDDHA treatment, whereas translation-related proteins were largely maintained. These patterns suggest that the transporter mutant undergoes a distinct proteomic response to iron limitation, retaining translation-associated machinery while showing reduced abundance of several iron-metabolism and cell-wall-associated proteins. In contrast, the ABC transporter functional category was enriched among proteins with increased abundance in Δ*tyt* under both conditions, suggesting that this remodeling reflects tyrosine transporter inactivation rather than iron deprivation itself (Fig. S8H–J).

Because several of the most strongly altered proteins, including IorAB, CD196_2223, and HpdBCA, are involved in amino acid metabolism^24^, we further examined this functional category. Under iron deprivation, 43 proteins associated with amino acid metabolism differed significantly between WT and Δ*tyt* (Welch’s *p* < 0.05; Fig. S8F). Reduced-abundance proteins were predominantly involved in amino acid catabolism, whereas the five most strongly increased proteins exceeding a 1.5-fold change were biosynthetic enzymes: TyrC, PheA, MetA, MtnN, and ProC2. More broadly, amino acid biosynthesis proteins were elevated in the mutant under complete CDMM (Fig. S8G), consistent with a broader biosynthetic remodeling response associated with impaired tyrosine uptake. This biosynthetic response was more pronounced during iron deprivation: TyrC and PheA were more strongly increased in Δ*tyt* than in WT under EDDHA treatment (4.3- and 4.2-fold versus 3.7- and 3.4-fold, respectively), while WT showed reduced MetA and ProC2 abundance. Thus, iron limitation amplifies the amino acid biosynthetic remodeling associated with tyrosine transport deficiency.

To validate the proteomic evidence for altered tyrosine catabolism, we quantified *p*-cresol production. The Δ*tyt* mutant produced significantly less *p*-cresol than WT under both complete and iron-limiting conditions (Fig. 5H), consistent with reduced abundance of components of the HpdBCA pathway. However, the Δ*hpdBCA* mutant remained as sensitive to iron deprivation as WT (Fig. 5I–J), indicating that impaired *p*-cresol synthesis alone is insufficient to explain the enhanced iron-deprivation resistance of the tyrosine transporter mutant. Together, these findings link tyrosine transport deficiency to altered labile and total cellular iron levels and extensive remodeling of iron-associated and amino acid metabolism. Although reduced *p*-cresol synthesis accompanies this metabolic reprogramming, it is insufficient to account for the tyrosine transport-deficient mutant’s enhanced resistance to iron deprivation.

### Tyrosine transport contributes to *C. difficile* virulence *in vivo*

Given that the tyrosine transport-deficient mutants exhibit increased resistance to iron deprivation *in vitro*, and that host-mediated iron restriction is an important defense against invading pathogens^6–8^, we asked whether tyrosine transport influences *C. difficile* pathogenesis *in vivo*. We orally gavaged mice with the Δ*tytA1* Δ*tyt2* mutant or its parental WT strain in a mouse model of acute *C. difficile* infection and relapse (Fig. 6A). The two strains exhibited similar sporulation and germination efficiencies (Fig. S10). During acute infection, mice infected with the Δ*tytA1* Δ*tyt2* mutant exhibited significantly less weight loss and lower diarrhea scores at day 4 post-infection than WT-infected mice (Fig. 6B–C and Table S5). In addition, colons from WT-infected mice were significantly shorter (Fig. 6D), consistent with more severe intestinal inflammation^25^. Fecal shedding of the mutant was also significantly lower than that of WT at days 2 and 14 post-infection (Fig. 6E–G), suggesting reduced intestinal bacterial burden. During relapse, differences between the groups were less pronounced; nevertheless, mice infected with the mutant continued to exhibit significantly less weight loss, milder diarrhea, and lower fecal shedding (Fig. 6B–E), consistent with an attenuated disease phenotype.

**Figure 6.**
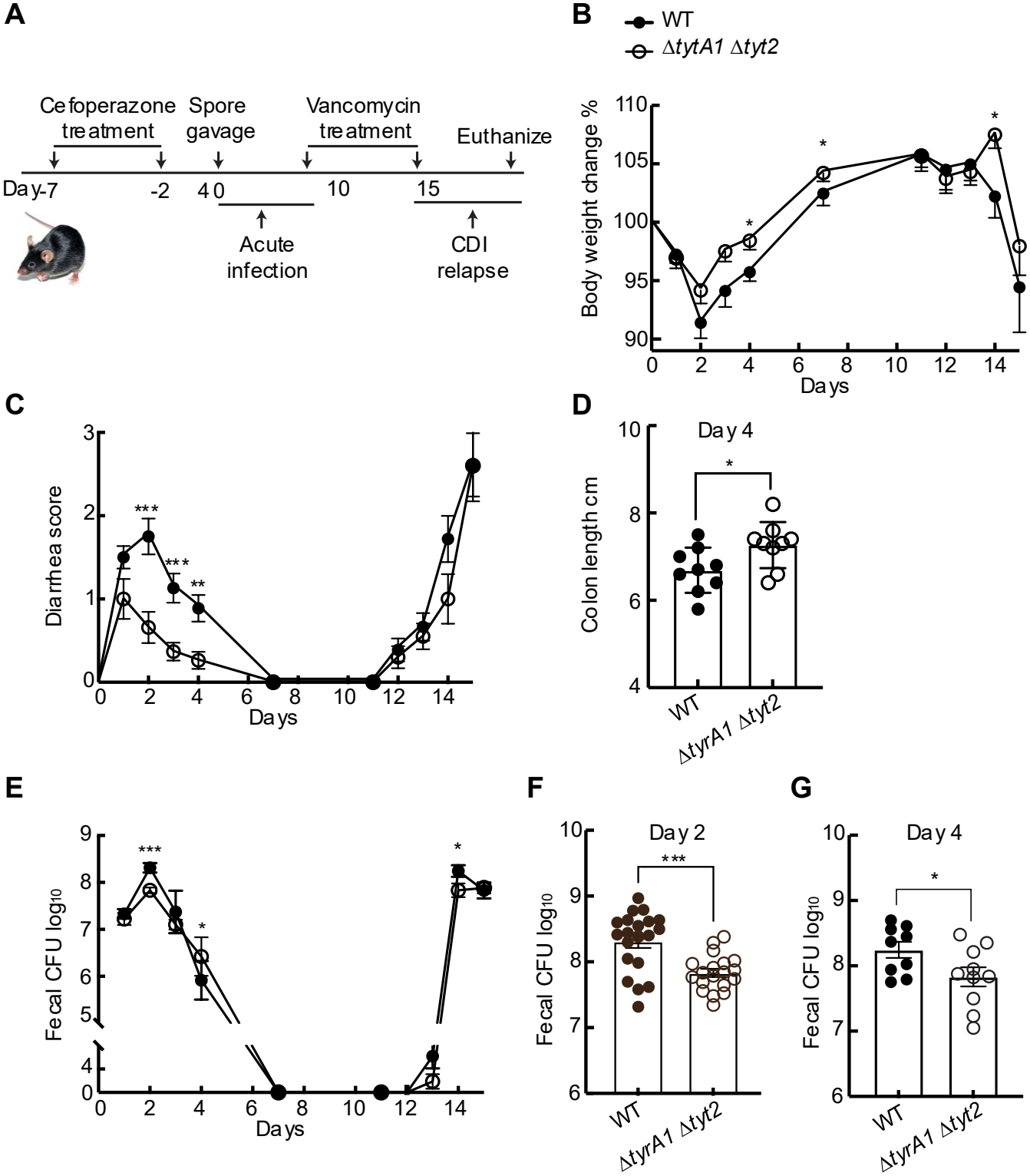
Tyrosine transporter deficiency attenuates *C. difficile* virulence in a mouse model of CDI. (A) Schematic of the acute infection and relapse mouse model. Mice were pretreated with cefoperazone (0.5 mg/mL) in drinking water before oral gavage with *C. difficile* spores. Following acute infection, mice received vancomycin treatment to induce disease relapse. (B) Body weight loss (B) and (C) diarrhea scores in C57BL/6J mice infected with WT or Δ*tytA1* Δ*tyt2* spores (n = 10–20). (D) Colon length measured on day 4 post-infection in mice infected with WT or Δ*tytA1* Δ*tyt2* (n = 9–10). (E) Fecal bacterial burden, determined by enumerating colony-forming units (CFUs) and expressed as log₁₀ CFU/g feces (n = 10–20). (F–G) Fecal bacterial burden on days 2 and 14 post-infection, respectively. Data are presented as mean ± SD. Experiments were performed independently twice with similar results. Statistical significance was determined using unpaired, two-tailed Student’s *t*-tests. *P* < 0.05; *P* < 0.001.

Because *p*-HPA and *p*-cresol levels have been reported to increase during CDI in mice^20,26^, we hypothesized that reduced *p*-cresol production might contribute to the attenuated phenotype of the Δ*tytA1* Δ*tyt2* mutant. Fecal tyrosine levels increased following *C. difficile* infection in both groups (Fig. S11), consistent with infection-associated alterations in intestinal amino acid metabolism. However, fecal tyrosine and *p*-cresol levels did not differ significantly between WT- and mutant-infected mice (Fig. S11). Thus, the attenuated infection phenotype was not accompanied by detectable differences in fecal tyrosine or *p*-cresol levels, although contributions from commensal microbial metabolism may obscure strain-specific effects^18,27,28^.

Together, our findings support a model in which tyrosine transport and metabolism connect ferrosome biogenesis with cellular iron homeostasis (Fig. 7). Tyrosine transporter inactivation alters intracellular tyrosine metabolism and iron homeostasis, potentially reducing cellular iron demand and favoring ferrosome formation. Consistent with this model, transporter-deficient mutants exhibit increased ferrosome abundance and enhanced resistance to iron deprivation, with ferrosomes contributing in part to this phenotype. Transporter inactivation also reduces *p*-cresol production, although this change alone does not explain the iron-deprivation resistance phenotype. Finally, loss of tyrosine transport attenuates *C. difficile* infection in vivo, without detectable differences in fecal tyrosine or *p*-cresol levels.

**Figure 7.**
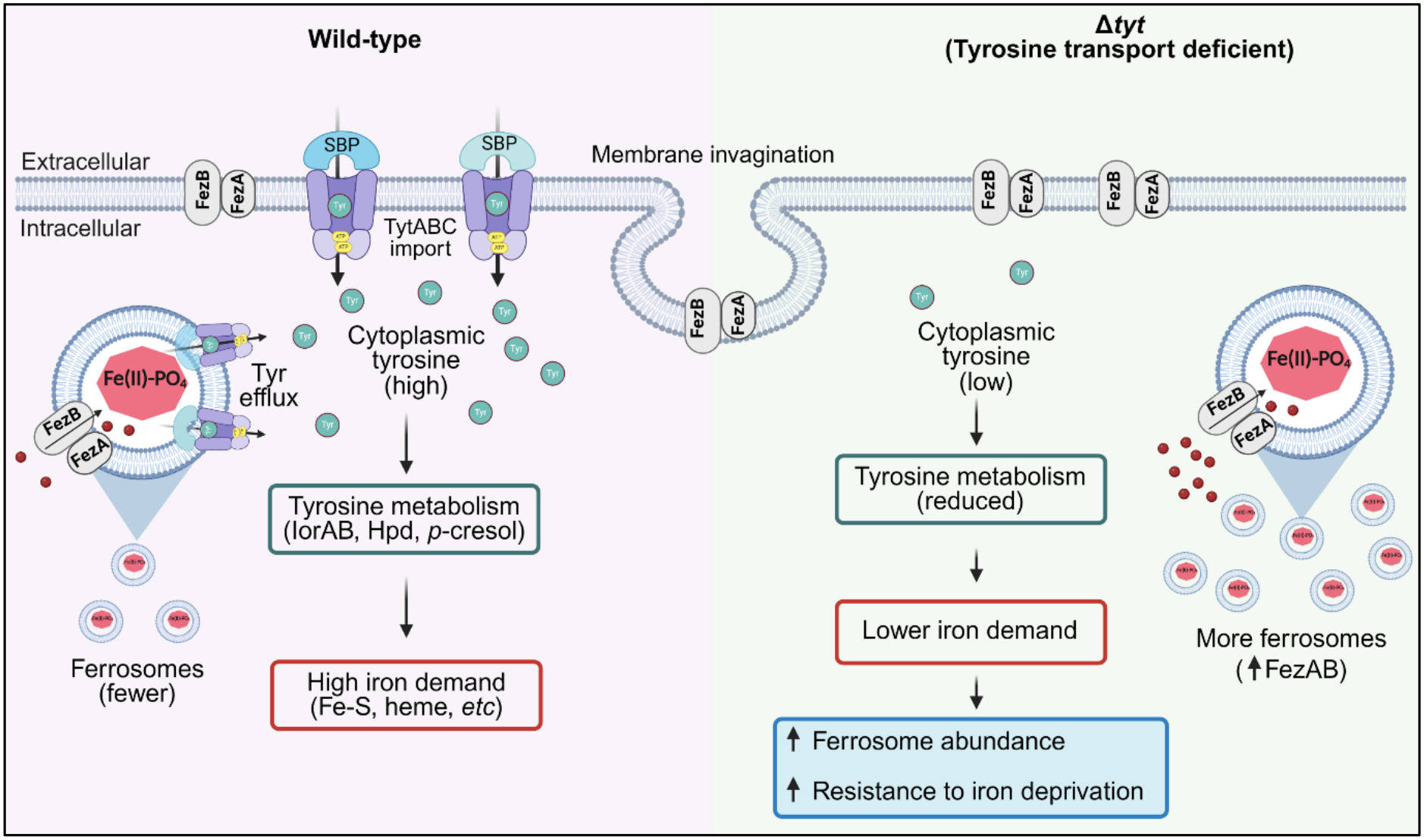
Tyrosine metabolism links ferrosome biogenesis to cellular iron homeostasis. (Left) In wild-type *C. difficile*, tyrosine is imported primarily through two ABC transporter systems (TytABC). These transporters are also associated with the ferrosome membrane, where their proposed inverted topology may facilitate tyrosine efflux from the ferrosome lumen into the cytoplasm, potentially limiting tyrosine accumulation and its interaction with iron within ferrosomes. Cytoplasmic tyrosine metabolism involves iron-dependent enzymes and contributes to cellular iron demand. Competition for intracellular iron may limit its availability for other essential iron-dependent pathways. (Right) Inactivation of tyrosine ABC transporters reduces tyrosine uptake and alters intracellular tyrosine metabolism. Reduced activity of iron-dependent metabolic pathways may lower cellular iron demand, potentially favoring iron allocation to ferrosomes and contributing to increased ferrosome abundance and enhanced resistance to iron deprivation. This model links tyrosine transport and metabolism with cellular iron homeostasis and ferrosome biogenesis.

## Discussion

Here, we identify an unexpected link between tyrosine transport, cellular iron physiology, and ferrosome biology in *C. difficile*. Characterization of two ferrosome-associated ABC transporters established their tyrosine specificity (Fig. 1) and revealed that their inactivation alters FezAB abundance, ferrosome formation (Figs. 3 and S5), and resistance to iron deprivation (Fig. 4). Notably, these mutants exhibited increased ferrosome formation (Fig. 3) and enhanced iron-deprivation resistance (Fig. 4) despite reduced total and labile intracellular iron, accompanied by broad changes in iron-associated protein abundance (Fig. 5). These findings suggest that ferrosome biogenesis is influenced not only by iron availability but also by the physiological and metabolic state of the cell.

The effect of tyrosine transporter inactivation on ferrosome biogenesis was strongly influenced by Fur status. While tyrosine transporter inactivation increased FezAB abundance and ferrosome formation in WT (Fig. 3), it suppressed ferrosome formation in the Δ*fur* background (Fig. S5), in which the ferrosome system (*fezXAB*) is constitutively derepressed^12^. Indeed, Fur deficiency in *C. difficile* induces extensive remodeling of cellular metabolism and iron-dependent pathways, much of which cannot be explained by direct Fur regulation alone^23^. Moreover, Fur activity can be modulated by redox conditions, highlighting its potential integration of iron homeostasis with broader physiological signals^9^. Thus, the Δ*fur* background may alter the regulatory and metabolic context in which tyrosine transport influences ferrosome biogenesis. Potential mechanisms include Fur-independent changes in *fezAB* transcription, altered FezA or FezB stability, or metabolic remodeling that indirectly affects organelle formation.

Tyrosine transporter mutants exhibited enhanced resistance to iron deprivation despite reduced total and labile intracellular iron (Figs. 4–5), indicating that their phenotype cannot be explained by increased cellular iron accumulation. Instead, tyrosine transporter inactivation may alter cellular iron utilization or metabolic requirements. Bacterial adaptation to iron limitation can involve remodeling of the metalloproteome and central metabolism, in addition to changes in iron acquisition. In *Bacillus subtilis*, dedicated iron-sparing mechanisms repress the production of selected iron-dependent proteins, including enzymes involved in the TCA cycle, respiration, and biosynthesis, thereby reallocating iron under limiting conditions^29,30^. Consistent with broader metabolic remodeling, proteomic analysis revealed reduced abundance of numerous iron-associated proteins (Fig. 5), raising the possibility that altered expression of iron-utilizing pathways contributes to the improved iron-limitation phenotype. However, whether these changes represent an active iron-sparing response or secondary consequences of altered metabolism remains unresolved. The failure of *hpdBCA* deletion to reproduce the iron-deprivation phenotype further indicates that enhanced resistance is not attributable solely to disruption of the iron-dependent *p*-cresol pathway (Fig. 5I–J). Thus, tyrosine transport deficiency may alter cellular iron economy through broader physiological changes, although the underlying mechanism remains to be established.

Ferrosomes contributed in part to the enhanced resistance of tyrosine transporter mutants, as disruption of *fezB* partially diminished this phenotype (Fig. 4F–G). This genetic interaction supports a functional role for ferrosomes during adaptation to iron deprivation. Ferrosomes have been proposed to act as intracellular iron-storage compartments that buffer iron availability, although the mechanisms governing iron mobilization from these organelles are unknown^14–16^. One possibility is that ferrosomes serve as a dynamically regulated iron reservoir that can contribute to cellular iron availability under limiting conditions, potentially reconciling increased ferrosome formation with reduced total and labile iron. However, our data do not directly demonstrate iron mobilization from ferrosomes or its transfer to essential cellular pathways. The partial genetic interaction suggests that ferrosomes contribute to, but do not fully explain, the enhanced resistance phenotype, consistent with additional metabolic adaptations operating in parallel.

The association of tyrosine ABC transporters with ferrosomes raises intriguing questions about their function in distinct membrane contexts. Protease-protection experiments support a topology in which substrate-binding proteins face the ferrosome lumen (Fig. 2), suggesting that these systems may regulate tyrosine distribution between the organelle and cytoplasm (Fig. 2E–F). Consistent with this possibility, targeted metabolomic analysis revealed substantially lower tyrosine abundance in ferrosomes than in the cytoplasm. Tyrosine is susceptible to oxidative modification by hydroxyl radicals generated through iron-dependent Fenton chemistry, producing hydroxylated derivatives such as DOPA, while oxidative tyrosyl-radical reactions can generate dityrosine^31–33^. We therefore speculate that ferrosome-associated transporters facilitate tyrosine efflux from the lumen, potentially limiting its accumulation and exposure to iron-associated oxidative chemistry within the compartment. Although the metabolomic and topology data support this model, direct transport measurements and characterization of tyrosine oxidation within ferrosomes will be required to establish its physiological significance.

Despite their enhanced resistance to iron deprivation *in vitro*, tyrosine transporter mutants were attenuated during murine infection (Fig. 6), indicating that adaptation to defined iron-limited conditions does not necessarily translate into increased fitness in the host. This phenotype is consistent with previous findings that the tyrosine-binding lipoprotein CD0873 (TytA1) contributes to epithelial adhesion and intestinal colonization in *C. difficile*^17^. Although tyrosine transporter inactivation reduced *p*-cresol production in culture, fecal *p*-cresol levels were comparable between WT- and mutant-infected mice (Fig. S11), suggesting that altered bulk *p*-cresol abundance alone is unlikely to explain attenuation. Moreover, fecal measurements may not reflect spatially restricted metabolite production or activity within the intestinal environment. Thus, attenuation may reflect impaired adhesion or colonization, broader physiological consequences of transporter disruption, or a combination of these effects, rather than changes in iron homeostasis or *p*-cresol production alone.

Collectively, our study establishes a functional relationship between tyrosine transport, cellular iron physiology, and ferrosome biogenesis in *C. difficile*. Tyrosine transporter inactivation alters ferrosome formation in a Fur-dependent context and enhances resistance to iron deprivation despite reducing intracellular iron, with ferrosomes contributing partially to this phenotype. However, these physiological changes do not translate into increased infection fitness. Our findings suggest that bacterial iron-storage organelles are integrated into broader metabolic and regulatory networks rather than functioning solely as passive iron depots. Defining how tyrosine transport influences FezAB regulation and whether ferrosome-stored iron can be mobilized will help clarify how these organelles contribute to bacterial adaptation under iron-restricted conditions.

## Methods

### Bacterial strains and growth conditions

All strains and plasmids used in this study are listed in Table S1. *C. difficile* CD196 WT and mutant strains were grown in an anaerobic chamber (90% nitrogen, 5% hydrogen, 5% carbon dioxide, Coy Lab Products) in brain-heart-infusion broth (BD Life Sciences) supplemented with 0.5% yeast extract (BD Life Sciences) (BHIS) or solid BHIS agar plates at 37 °C with appropriate antibiotic selection. *E. coli* strains were grown at 37 °C in lysogeny broth (LB) or LB agar plates supplemented with appropriate antibiotics. The concentrations of antibiotics used in this study were: thiamphenicol (10 μg/ml), chloramphenicol (25 μg/ml), and tetracycline (10 μg/ml).

### Plasmid construction

The *C. difficile tytA1*-targeted CRISPR plasmid was constructed by amplifying ∼500 bp upstream and downstream homology regions using primer pairs tytA1up_fwd/tytA1up_rev and TytA1down_fwd/ TytA1down_rev, as listed in Table S1. The amplified fragments were inserted into the NotI and XhoI sites of pKM197 via the Gibson assembly. The TytA1_gRNA_gblock was cloned into the KpnI- and MluI-digested pKM197 plasmid as described previously^12^. The resulting plasmid pKM197-*TytA1*, confirmed by whole plasmid sequencing, was transformed into *E. coli* DH5α for propagation, and subsequently transformed into E. coli HB101 for conjugation. The plasmid was transferred into *C. difficile* CD196 WT via *E. coli* HB101-mediated conjugation, and transconjugants were verified by colony PCR. CRISPR-Cas9 was induced by passaging positive transconjugants on agar plates containing 1% xylose. Deletion mutants were screened by colony PCR using external primers flanking the target locus (TytA1_ck2_fwd/rev) and internal primers within *CD196_tytA1* (TytA1_ck1_fwd/rev). Confirmed mutants were cured of the plasmid by eight serial passages in BHIS. Deletions were verified by Sanger sequencing and whole-genome sequencing.

The *CD196_TytA2* and CD196_*fezB* deletion mutant was constructed, screened, cured, and verified using the same CRISPR-Cas9 procedure and passaging conditions as described above for *TytA1*, using gene-specific primers to *TytA2* or *fezB* (Table S1).

To generate mutants lacking the entire *tytA1B1C1* or *tytA2B2C2* gene cluster, the pKM197-*TytA1* plasmid was modified by retaining the same guide RNA targeting *tytA1* while altering the homology arms. Specifically, the upstream homology region was replaced with an approximately 500-bp region upstream of *tytC2*, while the downstream homology arm from the original *tytA1* construct was retained. Conjugation, CRISPR-Cas9 induction, mutant screening, plasmid curing, and sequence verification were performed as described above.

Complementation plasmids were constructed using HiFi DNA Assembly (New England Biolabs). Oligonucleotide primers (Table S2) were synthesized by Integrated DNA Technologies. To generate a C-terminally 3×FLAG-tagged TytA1, the *tytA1* coding sequence was fused in frame by stitching PCR to a 15-bp sequence encoding a Gly₅ linker, followed by the 3×FLAG coding sequence and a stop codon. The construct included 278 bp of upstream regulatory sequence comprising the 148-bp region upstream of *tytA1* joined directly to the 130-bp region upstream of *tytC1*, representing the native promoter (P_N). The assembled fragment was cloned into the *E. coli–C. difficile* shuttle vector pDSW1728 using Gibson assembly. TytA1–3×FLAG expression was confirmed by Western blotting using an anti-FLAG antibody.

### Targeted quantification of aromatic amino acids

Tyrosine, phenylalanine, and tryptophan were quantified in complex biological matrices using a previously described protocol^34,35^, with modifications. *C. difficile* strains were inoculated from single colonies into BHIS and cultured overnight anaerobically at 37 °C. Overnight cultures were subcultured 1:50 into tryptone–yeast extract (TY) medium and incubated for an additional 6 h at 37 °C. Following measurement of optical density, cells were harvested by centrifugation at 4,000 × *g* for 10 min at 4 °C. Cell pellets were resuspended in 600 μL of prechilled 80% (v/v) methanol and lysed by bead beating using a FastPrep-24 instrument (4.5 m/s, 45 s, two cycles). Samples were incubated on ice for 30 min to precipitate proteins and cellular debris, followed by centrifugation at 16,000 × *g* for 20 min at 4 °C. The resulting supernatants were collected for LC–MS analysis.

Fecal samples were weighed before freezing, thawed on ice, and resuspended in 600 μL of prechilled 80% (v/v) methanol. Samples were vortexed for 30 s and homogenized by bead beating. Following incubation on ice for 30 min, samples were centrifuged, and the clarified supernatants were collected for LC–MS analysis.

Metabolites were analyzed using an Agilent 6460 triple quadrupole mass spectrometer operated in positive electrospray ionization mode. Multiple-reaction monitoring transitions were 182.1 → 136.0 for tyrosine, 166.1 → 120.0 for phenylalanine, and 205.1 → 188.1 for tryptophan. Peak identification and integration were performed using Agilent MassHunter Workstation Quantitative Analysis software. Analyte concentrations were determined using external calibration curves generated from authentic standards and normalized to cellular optical density or initial fecal wet weight.

### Cell fractionation and western blotting analysis

*C. difficile* cell pellets harvested from 30 mL of culture were resuspended in 1 mL of ice-cold lysis buffer containing 50 mM Tris-HCl (pH 7.5), 150 mM NaCl, 5 mM EDTA, and 5 mM MgSO₄, supplemented with 1 mM phenylmethylsulfonyl fluoride (PMSF)^12^. Cells were disrupted using a FastPrep bead-beating instrument at 4.5 m/s for 45 s over five cycles, with samples kept on ice between cycles to prevent overheating. The resulting lysates were centrifuged at 10,000 × *g* for 20 min at 4 °C to remove unlysed cells and cellular debris. The supernatants were collected as whole-cell lysates (WCL) and balanced for subsequent ultracentrifugation. Membrane fractions were isolated by ultracentrifugation at 80,000 rpm for 1 h 15 min at 4 °C using an Optima MAX-TL ultracentrifuge (Beckman Coulter). The resulting supernatants were collected as the cytosolic fractions, and the membrane pellets were resuspended in 100 μL of ice-cold lysis buffer. Protein concentrations in the subcellular fractions were determined using the Bradford assay.

Protein samples (10 μg per lane) were mixed with 6× SDS sample loading buffer and adjusted to a final volume of 18 μL before heating at 95 °C for 10 min. Samples and 3 μL of prestained protein ladder (Precision Plus Protein Dual Color Standards; Bio-Rad) were loaded onto Mini-PROTEAN TGX Stain-Free Precast Gels and separated by SDS-PAGE. Proteins were then transferred to nitrocellulose membranes using the Trans-Blot Turbo Transfer System (Bio-Rad). Membranes were blocked in blocking buffer for 30 min at room temperature with gentle agitation and incubated overnight at 4 °C with rabbit anti-FezA or anti-FezB antibodies^14^, or mouse anti-FLAG antibody, at a 1:5,000 dilution. Membranes were washed five times with 1× TBST and incubated with HRP-conjugated secondary antibodies diluted 1:5,000 in blocking buffer for 1 h at room temperature. Following five additional washes with TBST, immunoreactive bands were detected using enhanced chemiluminescence (ECL) substrate (Promega) and imaged with a ChemiDoc imaging system (Bio-Rad).

### TEM and STEM

Briefly, cells harvested from exponential-phase cultures were washed three times with 0.1 M HEPES buffer (pH 7.0) to remove residual culture medium. The washed cells were resuspended in 20–50 μL of 0.1 M HEPES buffer to obtain a concentrated suspension. A 30 μL aliquot of the suspension was applied directly to Formvar/carbon-coated copper grids (400 mesh) and incubated at room temperature for 20 min. The grids were then transferred onto 100 μL droplets of 2.5% (v/v) glutaraldehyde in 0.1 M HEPES buffer and fixed in the dark at room temperature for 30 min. Following fixation, the grids were washed three times by sequential immersion in droplets of ultrapure water. Excess water was gently blotted from the edges of the grids using Kimwipes between washes. The grids were air-dried completely at room temperature before TEM and STEM analyses^12^.

### RNA extraction and qPCR

To determine the transcriptional levels of *fezA* and *fezB* in the Δ*fur* and Δ*fur* Δ*tytA1* Δ*tytA2* strains, *C. difficile* strains were grown overnight anaerobically at 37 °C in BHIS medium, subcultured 1:50 into fresh BHIS medium, and incubated for 6 h. To assess the effects of iron deprivation on *fezA* and *fezB* transcription, WT and Δ*tytA1* Δ*tytA2* cultures were normalized to the same OD and inoculated at a 1:100 dilution into fresh CDMM or iron-free CDMM supplemented with 12.5 μM EDDHA. Cultures were then incubated for 18–19 h. Aliquots (3 mL) were harvested by centrifugation at 4 °C for 10 min, and cells were processed for total RNA extraction as previously described^12^.

### Ferrosomes isolation

Ferrosomes were isolated from *C. difficile* using a density-based ultracentrifugation procedure adapted for bacterial membrane-bound organelles^12^. Cells from 1 L cultures were harvested by centrifugation at 7,500 rpm for 30 min at 4 °C. Cell pellets were washed once with 40 mL of ice-cold phosphate-buffered saline (PBS) and stored at −80 °C until processing. Frozen cell pellets were resuspended in 20 mL of ice-cold lysis buffer containing 10 mM Tris-HCl (pH 7.4), 50 mM NaCl, 10 μM EDTA, and 250 mM sucrose. The suspension was supplemented with an EDTA-free protease inhibitor cocktail (0.5 tablet per 20 mL; Roche), 1 μL of DNase I, and 1 μL of RNase A. Cells were disrupted by probe sonication at 45% amplitude using 15-s pulses followed by 45-s intervals, for a total duration of 20 min, while samples were maintained in an ice-water bath. Unlysed cells and cellular debris were removed by centrifugation at 13,000 rpm for 40 min at 4 °C. The resulting supernatant was filtered through a 0.22-μm polyethersulfone (PES) syringe filter. A 1-mL aliquot of the filtrate was retained as the whole-cell lysate (WCL), and the remaining filtrate was used for ferrosome isolation.

For density-based isolation, 10 mL of 65% (w/v) sucrose solution was layered at the bottom of ultracentrifuge tubes, and 10 mL of clarified lysate was gently overlaid along the tube wall to maintain a sharp interface. Samples were centrifuged at 40,000 rpm for 2 h at 4 °C. The supernatant was carefully collected and retained as the cytosolic fraction. The ferrosome-containing pellet was washed with 40 mL of HEPES-buffered saline (10 mM HEPES, pH 7.0, 150 mM NaCl) and centrifuged at 40,000 rpm for 30 min at 4 °C to remove residual sucrose. The washing step was repeated, and the final pellet was resuspended in 200 μL of ice-cold HEPES-buffered saline, aliquoted, and stored at −80 °C for subsequent TEM and metabolomic analyses.

### Growth curves

*C. difficile* strains were grown overnight in BHIS broth at 37 °C under anaerobic conditions, subcultured at a 1:50 ratio into fresh BHIS broth, and incubated for an additional 6 h. Cultures were then normalized to the same optical density (OD) and inoculated at a 1:100 ratio into complete CDMM or iron-free CDMM supplemented with the indicated treatments. For growth assays shown in Fig. 5, strains were prepared as described above and inoculated at a 1:100 ratio into CDMM or BHIS medium containing or lacking streptonigrin, as indicated. Cell density (OD₆₀₀) was monitored automatically at 15-min intervals for 24 h at 37 °C under anaerobic conditions with continuous shaking using a BioTek Epoch 2 microplate reader (Agilent). Experiments were performed independently three times. Data are presented as means ± standard deviations (SD).

### Germination assay

Spore germination efficiency was evaluated for *C. difficile* CD196 WT and the Δ*tytA1*Δ*tytA2* mutant according to a previously described protocol, with modifications^12^. Purified spores were suspended in 1 mL of BHIS medium supplemented with 1% (w/v) sodium taurocholate as a germinant and incubated anaerobically at 37 °C. Aliquots (100 μL) were collected at the indicated time points, immediately centrifuged, and resuspended in 100 μL of sterile ultrapure water. The suspensions were then heat-treated at 65 °C for 15 min to eliminate vegetative cells while preserving heat-resistant spores. Samples were serially diluted in sterile PBS and plated on BHIS agar supplemented with 0.1% (w/v) sodium taurocholate for enumeration. Germination efficiency was calculated based on the reduction in heat-resistant spore counts relative to the initial baseline.

### *C. difficile* infection (CDI) model

Animal experiments were conducted at the Yale University West Campus animal facilities. Six-week-old male C57BL/6J mice purchased from Jackson Laboratories were used for *C. difficile* infection experiments. Mice were housed five per cage with autoclaved bedding, provided autoclaved water and irradiated food, and allowed to acclimate for 5 days before experimentation. Animals were maintained on a 12-h light/12-h dark cycle at an average temperature of 70 °F and 35% relative humidity. Cage changes were performed every other week in a laminar-flow hood. All mice were culture-negative for *C. difficile* before infection. For CDI experiments in conventional mice, animals received 0.5 mg/mL cefoperazone (MedChemExpress LLC) in drinking water ad libitum for 5 days, followed by a 2-day washout period with regular drinking water. On day 0, mice were orally gavaged with approximately 10⁵ CD196 spores suspended in sterile PBS. On day 4, surviving mice received 0.4 mg/mL vancomycin in drinking water ad libitum to treat the infection. Vancomycin-containing water was withdrawn when fecal *C. difficile* CFU counts fell below the limit of detection. Disease progression during acute infection and relapse was monitored daily by measuring body weight and assessing diarrhea according to the scoring criteria provided in Supplementary Table 4. Fecal *C. difficile* burdens were quantified daily during the acute infection and relapse periods. Fecal samples were collected, homogenized in PBS, serially diluted, and plated onto taurocholate–cycloserine–cefoxitin–fructose agar (TCCFA) for enumeration. Before necropsy, mice were humanely euthanized by CO₂ inhalation followed by cervical dislocation. Colon lengths were measured, and cecal contents and tissue samples were collected and stored at −80 °C for subsequent analyses. A portion of the cecal contents was maintained at room temperature and processed on the day of necropsy for bacterial enumeration.

### Para-cresol measurement by LC-MS

Unconjugated *p*-cresol in bacterial culture and fecal samples was quantified by liquid chromatography–tandem mass spectrometry (LC–MS/MS) following derivatization with dansyl chloride to enhance ionization efficiency^36^. Briefly, 100 μL of fecal supernatant prepared in H₂O was mixed with 300 μL of ice-cold acetonitrile, vortexed, and incubated at −20 °C for 20 min to precipitate residual proteins. Samples were then centrifuged at 12,000 × *g* for 7 min at 4 °C. A 200 μL aliquot of the resulting supernatant was transferred to a fresh reaction tube and mixed with 50 μL of 0.1 M carbonate–bicarbonate buffer (pH 10), 125 μL of ultrapure water, and 125 μL of 2 mg/mL dansyl chloride solution. The reaction mixture was vortexed and incubated at 60 °C for 10 min to allow derivatization. Derivatized products were extracted by adding 2.5 mL of *n*-hexane (Thermo Scientific). The organic phase was collected, evaporated to dryness under vacuum using a Genevac system, and reconstituted in 1.0 mL of acetonitrile–water (1:1, v/v). A 5 μL aliquot was injected into an ultra-performance liquid chromatography (UPLC) system coupled to an Agilent 6550A quadrupole time-of-flight mass spectrometer equipped with a positive-mode electrospray ionization (ESI⁺) source. Analyte concentrations were determined using external calibration curves generated within the same LC–MS run.

## Data Availability

All relevant data are within the manuscript and its Supplementary Information.

## Acknowledgments

We thank members of the Pi Laboratory for critical comments of the manuscript. We thank Emily Reagle, Dr. Qihao Wu and Dr. Jason Crawford for their advice on p-cresol quantification. This work was supported by the National Institutes of Health grant DP2 AI184552 (H.P.) and the Searle Scholars Program through a Searle Scholar Award (SSP-2025-109) to H.P. The contents of this publication are solely the responsibility of the authors and do not necessarily represent the official views of NIH.

## Author Contributions

D.W. and H.P. conceived and designed the experiments. D.W. and Z.D. conducted mouse infection studies, M.Y., Y.L. and K.M.F. performed the STEM imaging experiments, and D.W. performed all other experiments. D.W. and H.P. wrote the paper with input from all authors. All authors reviewed the paper.

## Supplementary Information

**Table S1.** Strains and plasmids used in this study.

| **Species** | **Genotype** | **Description** | **Reference** |
|---|---|---|---|
| *C. difficile* strain CD196 | WT | Wildtype laboratory stock | Lab stock |
|  | Δ*tytA1* | Lacking the *tytA* reading frame (clean deletion) | This study |
|  | Δ*tyt2* | CRISPR-Cas9 editing of *tytA2* resulted in an unintended ~3.5 kb on-target deletion across the duplicated cluster, extending from within *tytC* through *tytC.* Whole-genome sequencing verified the concomitant loss of *tytA2* and *tytB2*. | This study |
|  | Δ*tytA1* Δ*tyt2* | Clean deletion of *tytA1* in the Δ*tyt2* background | This study |
|  | Δ*tyt* | Clean deletion of the complete 6.4 kb genomic locus spanning from *tytA1* through *tytC2* | This study |
|  | Δ*fezB* | Lacking the *fezB* reading frame (clean deletion) | Pi *et al*.<sup>12</sup> |
|  | Δ*tytA1* Δ*fezB* | Clean deletion of *fezB* in the Δ*tytA1* background | This study |
|  | Δ*fur* | Lacking the *fur* reading frame (clean deletion) | Lab stock |
|  | Δ*fur* Δ*tytA* Δ*tyt2* | Clean deletion of *fur* in the Δ*tytA* Δ*tyt2* background | This study |
|  | Δ*fur* Δ*fez* | Clean deletion of *fezXAB* and *fur* reading frame | Lab stock |
|  | Δ*fur* Δ*tytA1* | Clean deletion mutant of *fur* and *tytA1* | This study |
|  | Δ*tytA1+*P<sub>*tytA1*</sub>-*tytA1* | Complementation of *tytA1* in trans | This study |
|  | Δ*tyt+*P<sub>*c*</sub>-*tyt1* | Complementation of *tyt1* in trans | This study |
|  | Δ*fur* Δ*fez+*P<sub>*N*</sub>-*tytA1-C-3xFLAG* | C-terminally 3xFLAG-tagged TytA1 to check protein localization | This study |
|  | Δ*fur* Δ*tytA1+*P<sub>*N*</sub>-*tytA1-C-3xFLAG* | C-terminally 3xFLAG-tagged TytA1 to check protein localization | This study |
| *E. coli* | DH5a WT | Wildtype laboratory stock for cloning | Lab stock |
|  | HB101 WT | Wildtype laboratory stock for cloning | Lab stock |
| **Plasmid** | **Description** |  | **Reference** |
| pKM197 | Plasmid harboring a CRISPR-Cas9 system for generating deletion mutants |  | Pi *et al*.<sup>12</sup> |
| pDSW1728 | Plasmid for complementation |  | Ransom *et al*.<sup>37</sup> |

**Table S2.**
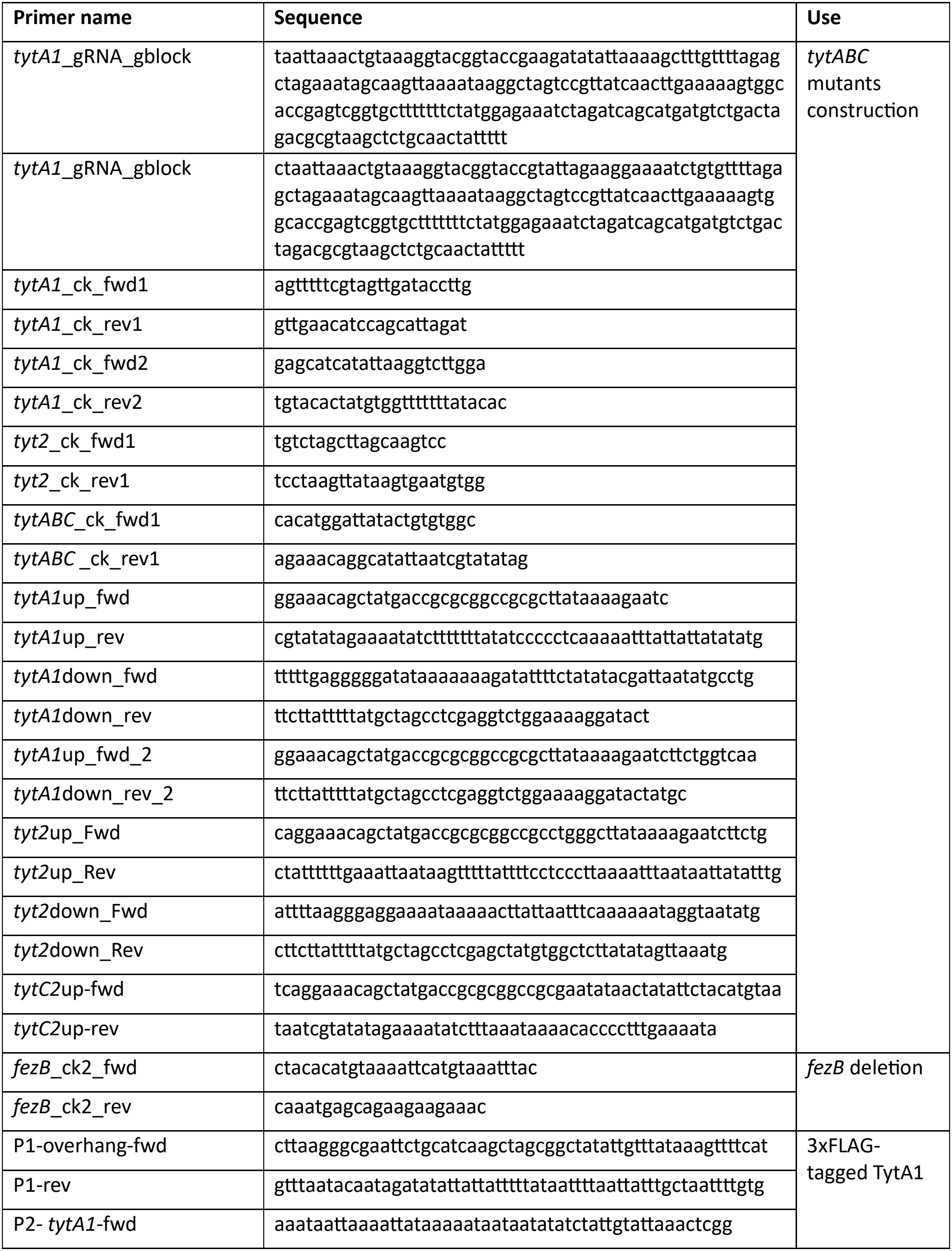
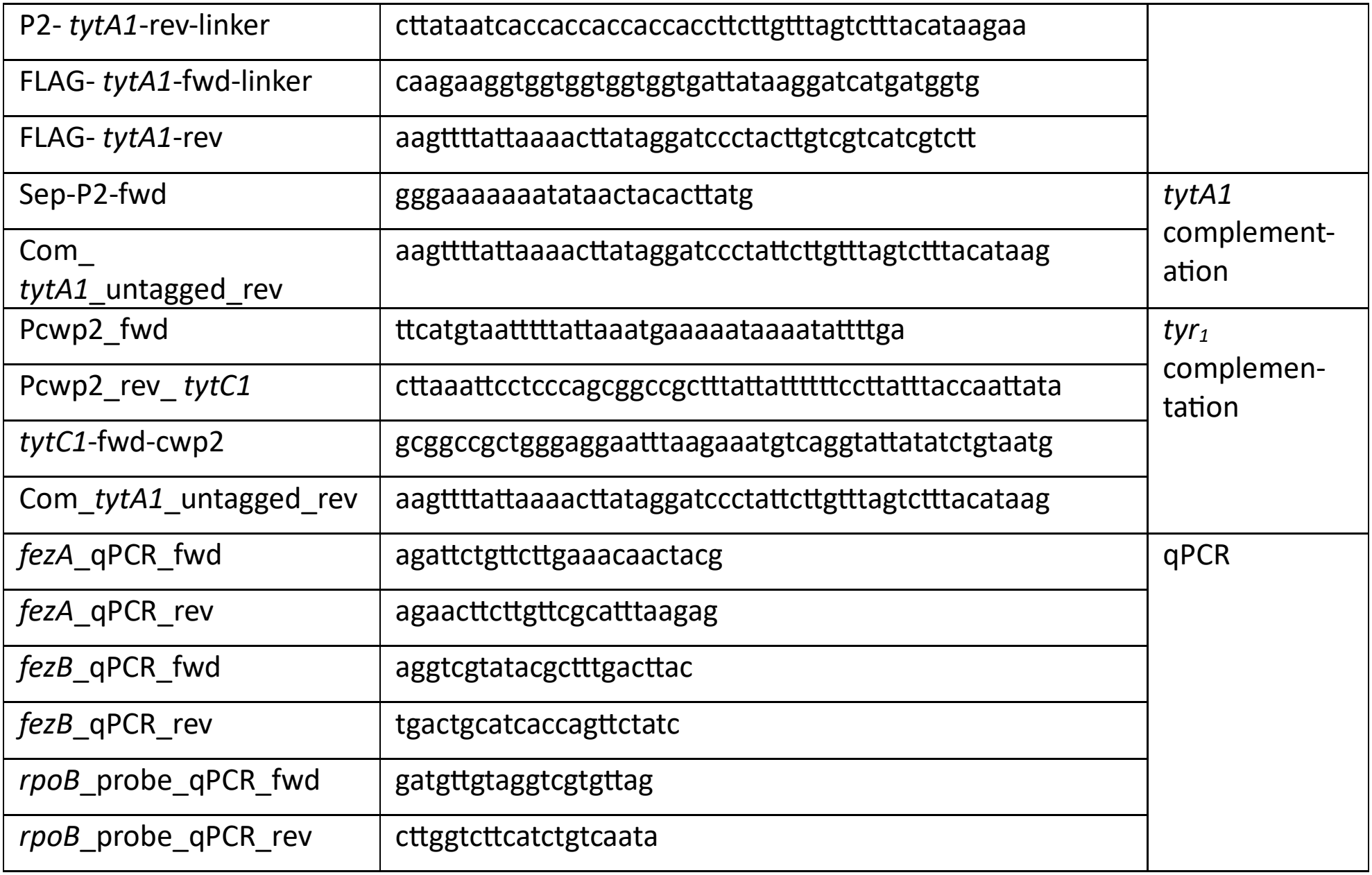
Oligonucleotides used in this study.

**Table S3.** Distribution and prevalence of *tytABC* operons among ferrosome-encoding and non-ferrosome-encoding species.

| ***tytABC* copies** |  | **FES (n=222)** | **G-FES (n=46)** | **NFS (n=715)** |  |
|---|---|---|---|---|---|
| 0 |  | 49.10% | 30.40% | 67.70% |  |
| 1 |  | 36.04% | 32.60% | 21.40% |  |
| 2 |  | 14.41% | 37.00% | 10.80% |  |
| 3 |  | 0.45% | 0.00% | 0.10% |  |
| ≥1 |  | 50.90% | 69.60% | 32.30% |  |
| Additional TytA1-like copy |  | 10.81% | 13.00% | 5.50% |  |
| **Comparison** | **Prevalence of ≥1 operon** |  | **Odds ratio (95% CI)** | **Pearson’s χ<sup>2</sup>** | **P value** |
| FES vs. NFS | 50.9% vs. 32.3% |  | 2.17 (1.60–2.95) | 25.21 | 5.15×10<sup>-7</sup> |
| G-FES vs. NFS | 69.6% vs. 32.3% |  | 4.79 (2.51–9.15) | 26.53 | 2.60×10<sup>-7</sup> |

Note: Values represent the percentages of species carrying zero, one, two, or three copies of the *tytABC* operon among ferrosome-encoding species (FES; n = 222), gut-associated ferrosome-encoding species (G-FES; n = 46), and non-ferrosome-encoding species (NFS; n = 715). The proportion of species carrying at least one *tytABC* operon (≥1 copy) is also reported. “Additional TytA1-like copy” indicates the percentage of species carrying at least one additional *tytA1*-like gene copy, as defined in the genomic analysis. Operon prevalence (≥1 vs. 0 copies) was compared between FES and NFS and between G-FES and NFS using two-sided Pearson’s chi-square tests. Odds ratios (ORs) and 95% confidence intervals (CIs) are reported.

**Table S4.** Iron metabolism-related proteins downregulated in CD196 Δ*tyt* mutant. Iron-binding proteins in *C. difficile* were identified in a previous study. ^23^.

| **Locus** | **Gene_ID** | **Log<sub>2</sub>FC (WT vs Δ*tyr*)** | ***P* value** |
|---|---|---|---|
| iorB | iorB | 4.187874688 | 0.000105456 |
| CD196_1382 | CD196_1382 | 0.903159482 | 0.000265167 |
| CD196_2222 | iorA | 4.25753278 | 0.000402069 |
| hpdC | hpdC | 1.958924232 | 0.001983882 |
| CD196_0291 | dhaT | 0.407721929 | 0.003469365 |
| CD196_0127 | CD196_0127 | 1.074608852 | 0.007214723 |
| CD196_3130 | hydN2 | 0.62902793 | 0.010275217 |
| CD196_0877 | fumB | 0.955623931 | 0.010609469 |
| CD196_0129 | CD196_0129 | 0.93994314 | 0.010818209 |
| CD196_2788 | CD196_2788 | -0.221799587 | 0.012361524 |
| CD196_0230 | purF | 1.356922318 | 0.014186553 |
| CD196_0353 | adhE | 0.651396354 | 0.017654795 |
| CD196_2753 | adhE | 0.651396354 | 0.017654795 |
| CD196_2999 | CD196_2999 | 0.957394512 | 0.018655927 |
| CD196_1546 | CD196_1546 | 0.948034377 | 0.021572883 |
| CD196_0128 | CD196_0128 | 0.986413855 | 0.022822017 |
| CD196_2181 | abfH | 0.58882804 | 0.024157975 |
| CD196_3098 | pflE | -0.781378071 | 0.024331116 |
| CD196_1964 | CD196_1964 | -0.378928935 | 0.025312029 |
| CD196_0774 | rbr | 1.478182718 | 0.028956137 |
| CD196_2689 | rbr2 | 1.478182718 | 0.028956137 |
| CD196_2184 | abfD | 0.927756814 | 0.029084547 |
| CD196_2041 | CD196_2041 | -0.607488301 | 0.029734489 |
| CD196_0130 | CD196_0130 | 0.50459181 | 0.033148156 |
| CD196_1573 | CD196_1573 | -0.74858527 | 0.040535251 |
| CD196_0876 | fumA | 1.100046437 | 0.041708213 |
| cooS | cooS | 0.542869495 | 0.044965569 |
| nagA | nagA | 0.73835348 | 0.049584665 |
| CD196_2089 | asrA | 3.987350372 | 0.052467957 |
| CD196_0198 | pyrK | 0.478421696 | 0.05322291 |
| CD196_2896 | CD196_2896 | 0.246980331 | 0.05352559 |
| cooC | cooC | 0.61278828 | 0.062713449 |
| CD196_0782 | CD196_0782 | 0.624957989 | 0.068878528 |
| CD196_1396 | CD196_1396 | 0.359622745 | 0.090559014 |
| CD196_0189 | CD196_0189 | 1.016113979 | 0.099520289 |
| CD196_0382 | hadB | 0.504683566 | 0.100611757 |
| CD196_3398 | CD196_3398 | 1.089792081 | 0.102081024 |
| CD196_1346 | CD196_1346 | 0.371725978 | 0.121111811 |
| hpdB | hpdB | 0.420110857 | 0.135775255 |
| CD196_2122 | CD196_2122 | 3.001653202 | 0.139552169 |
| CD196_2795 | CD196_2795 | 0.313758515 | 0.142488718 |
| CD196_3181 | hymA | 0.282646246 | 0.146572362 |
| fdhD | fdhD | 0.861883974 | 0.175728923 |
| CD196_0776 | rbo | 0.358993192 | 0.206972473 |
| CD196_0502 | CD196_0502 | -0.079953878 | 0.254371909 |
| CD196_1637 | moaA | -0.440443326 | 0.266868966 |
| CD196_0995 | rnfC | -0.227090435 | 0.282558028 |
| CD196_1397 | CD196_1397 | 4.299996392 | 0.285399318 |
| CD196_3183 | hymC | 0.286787432 | 0.298996292 |
| CD196_0863 | leuC | -0.534504752 | 0.30111675 |
| CD196_3129 | hydA | 0.154725817 | 0.334465782 |
| CD196_0567 | CD196_0567 | 0.378408319 | 0.387526769 |
| CD196_3128 | hydN1 | -0.238433795 | 0.402376633 |
| CD196_0568 | CD196_0568 | 0.34589896 | 0.452960924 |
| CD196_3036 | sdaB | -0.065529934 | 0.508441204 |
| CD196_1000 | rnfB | 0.093105451 | 0.53897475 |
| CD196_0705 | plfA | 0.174481646 | 0.592723672 |
| CD196_1340 | CD196_1340 | 0.070924811 | 0.629887445 |
| CD196_1616 | CD196_1616 | 0.108135487 | 0.645209038 |
| CD196_2058 | CD196_2058 | 0.109880614 | 0.672164734 |
| CD196_2727 | fhuD | -0.163186586 | 0.739153151 |
| CD196_2088 | asrB | -0.053588958 | 0.77454158 |
| CD196_2032 | CD196_2032 | 0.061908209 | 0.949623813 |

**Table S5.**
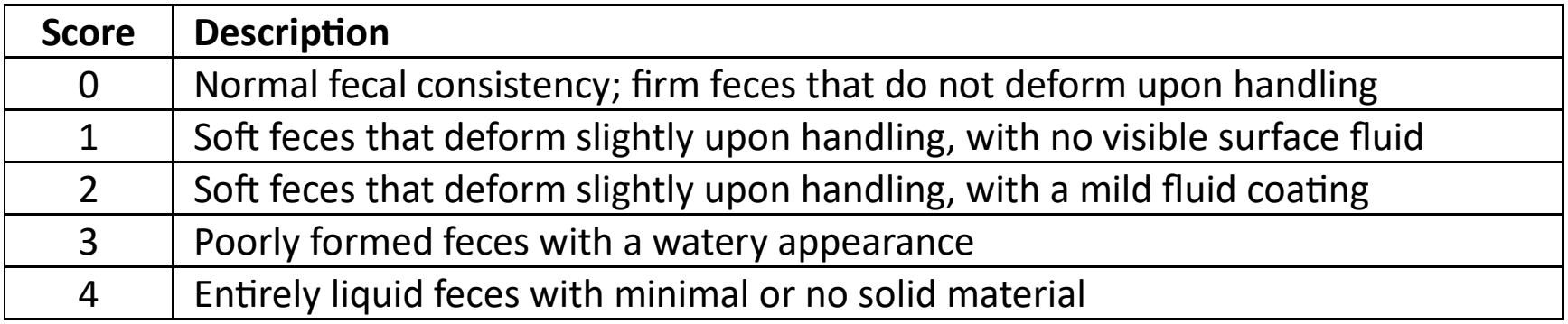
Scoring criteria for assessment of diarrhea severity.

**Figure S1.**
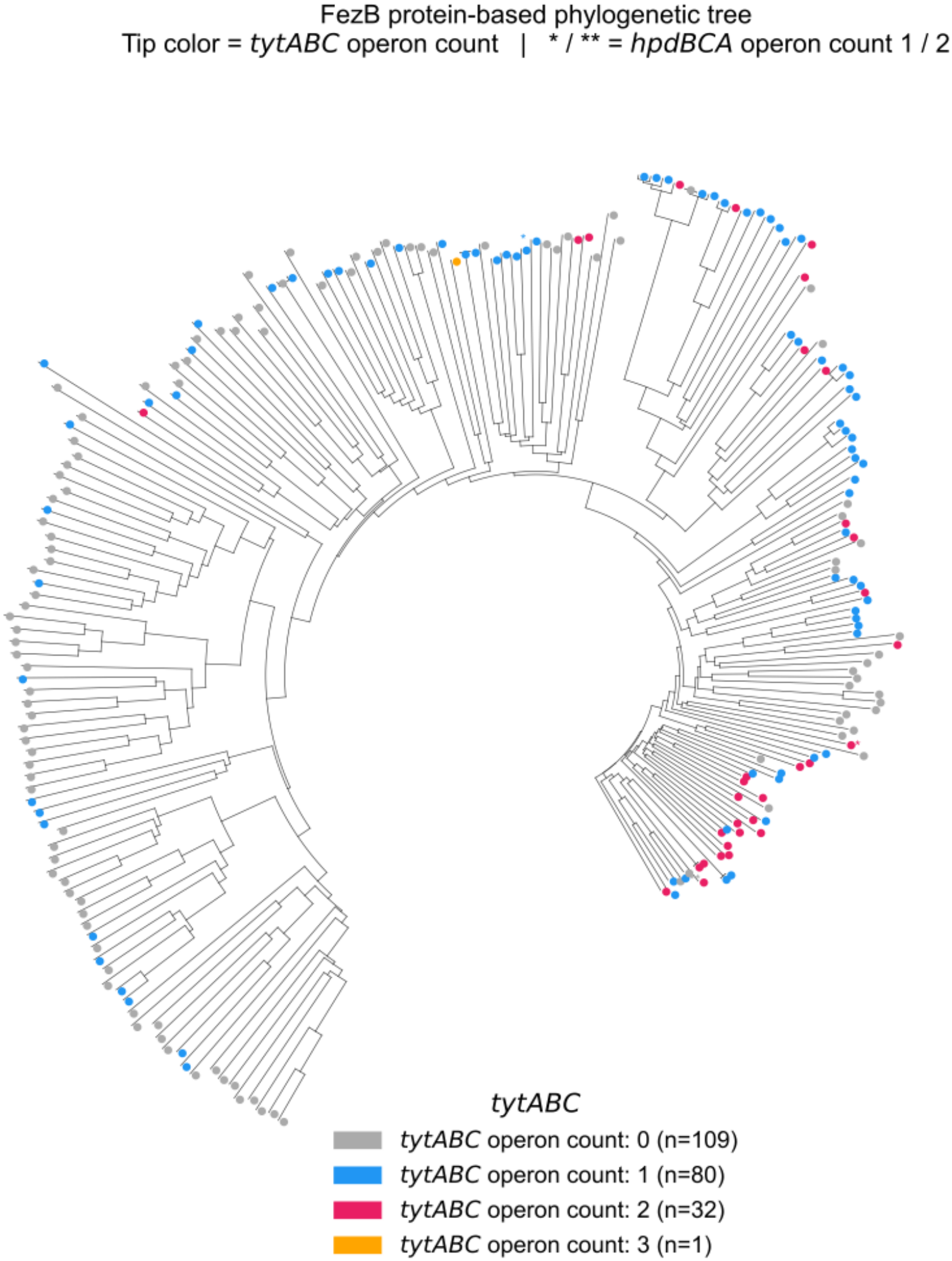
*tytABC* operons are enriched among ferrosome-encoding species. FezB protein-based phylogenetic tree of 222 ferrosome-encoding species from diverse environmental and host-associated habitats. Species are color-coded according to the number of *tytABC* operons identified in their genomes. The species included in the phylogenetic tree and the copy numbers of *fez*, *tytABC*, and *hpdBCA* operons are listed in supplemental Table S3.

**Figure S2.**
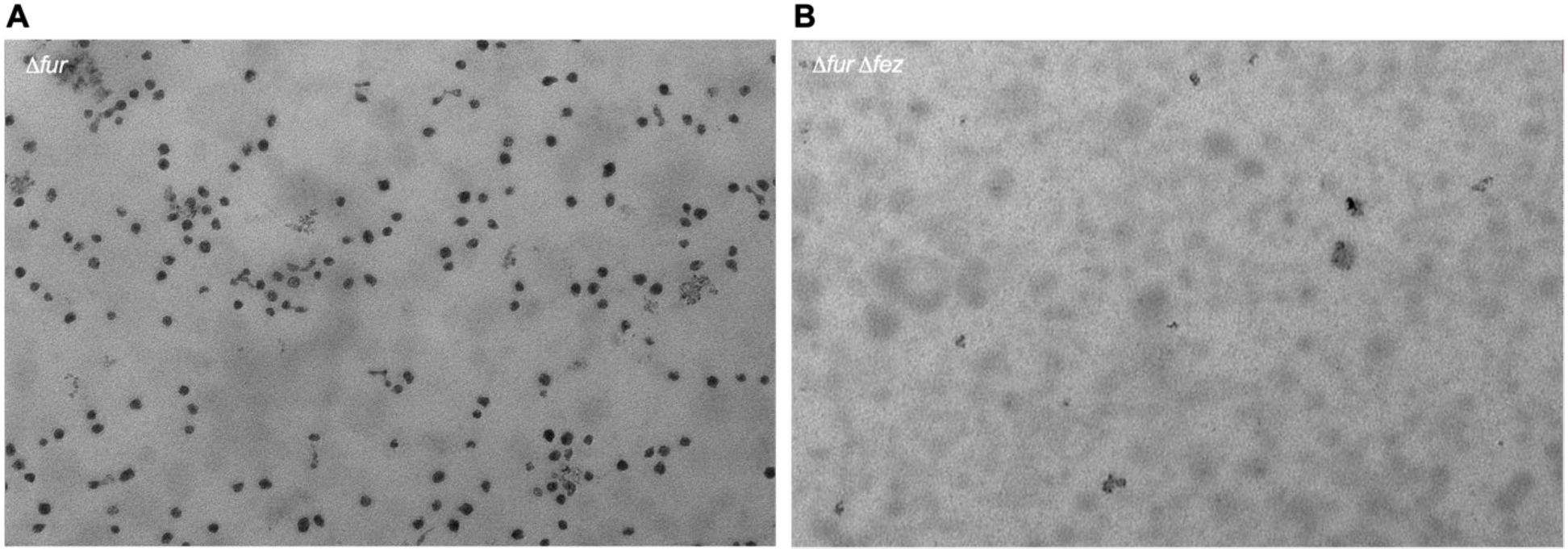
TEM images of isolated ferrosomes. Representative transmission electron microscope (TEM) images of (A) isolated ferrosomes from Δ*fur* and (B) the non-ferrosome control Δ*fur* Δ*fez* strain.

**Figure S3.**
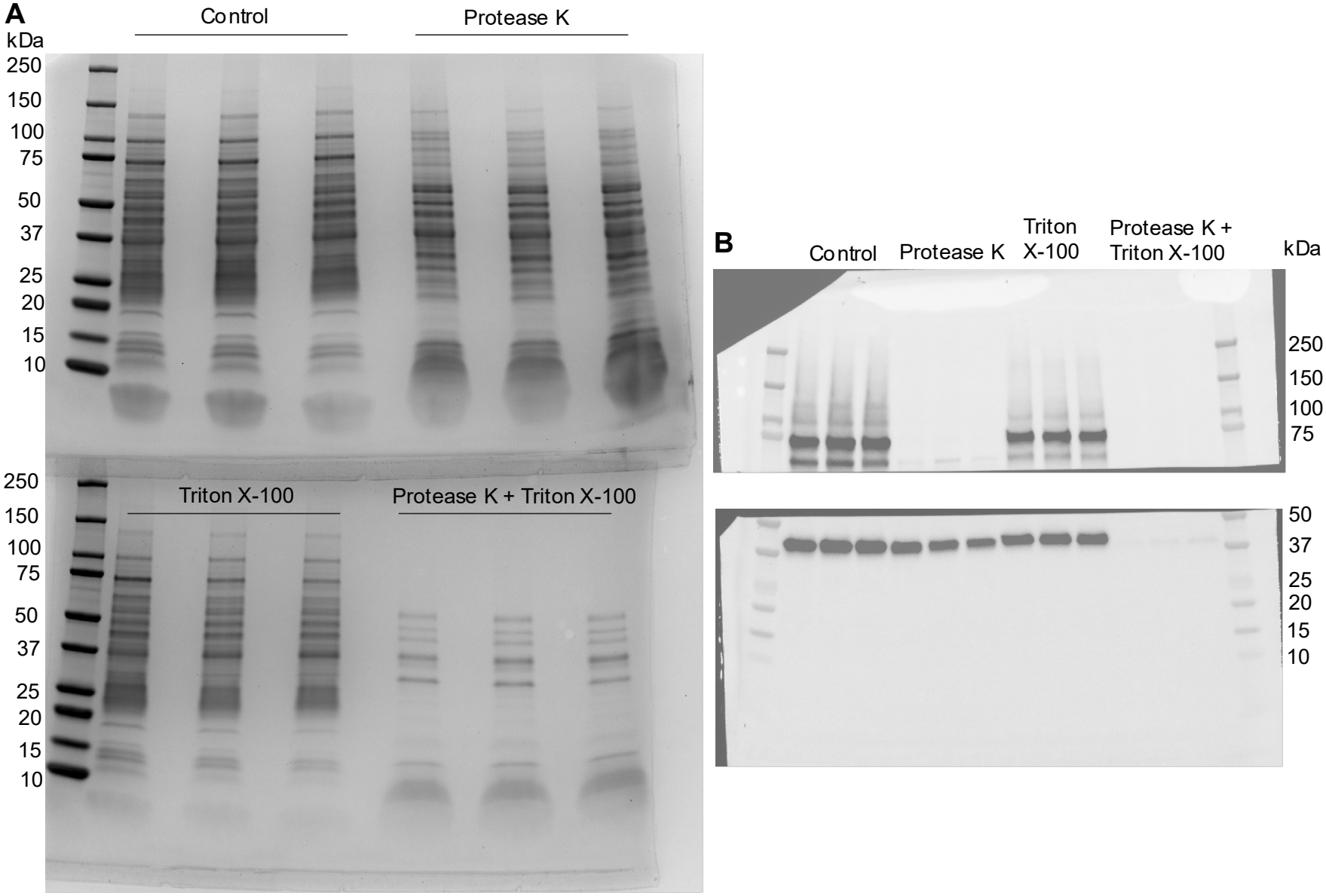
Western blot analysis and loading controls for the proteinase K protection assay using isolated ferrosomes. (A) Coomassie Blue-stained SDS–PAGE gel showing total protein loading in untreated ferrosomes (Control) and samples treated with proteinase K (20 µg/mL), Triton X-100 (10%), or both. (B) Western blot detection of FezB (∼76 kDa) and 3×FLAG-tagged TytA1 (∼36 kDa) using anti-FezB and anti-FLAG antibodies, respectively.

**Figure S4.**
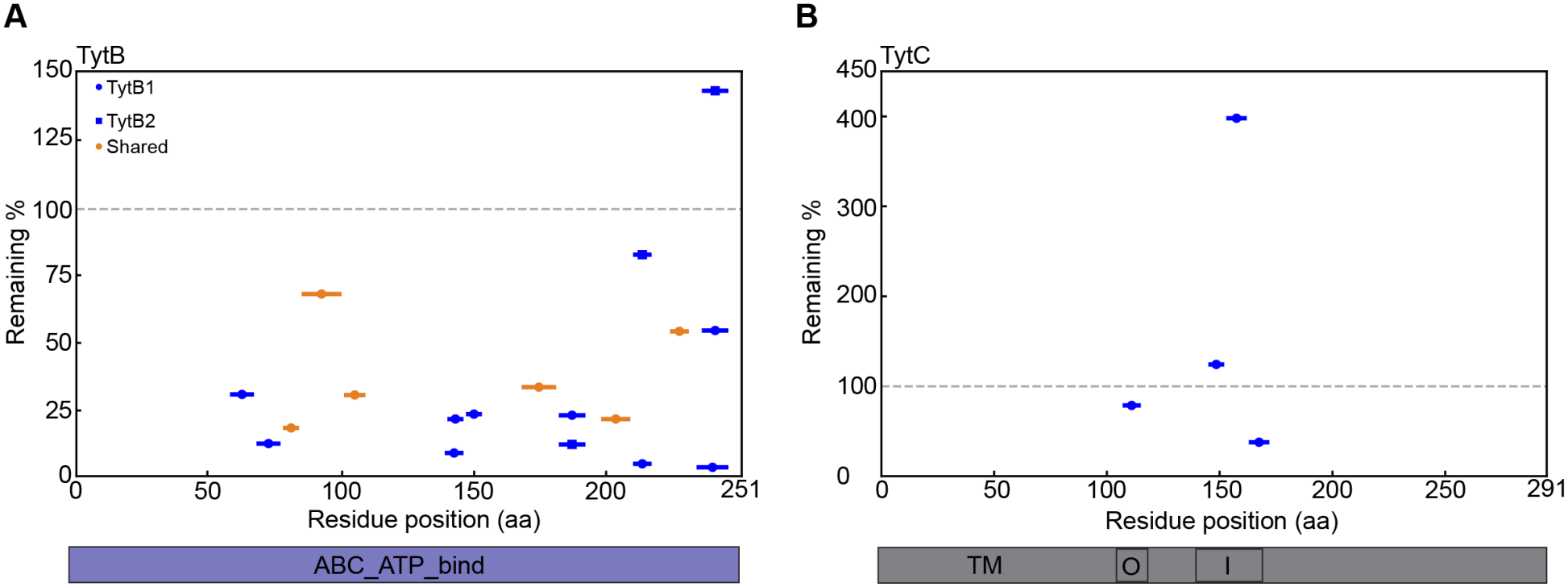
Peptide-level analysis of TytB and TytC protease accessibility. Isolated ferrosomes from Δ*fur* were incubated with 20 µg/mL proteinase K (PK) or left untreated, and peptide abundances were quantified by LC–MS. For each peptide, the percentage remaining was calculated as 100 × (abundance in the PK-treated sample / abundance in the untreated control). The dashed line indicates 100% (no change). (A) TytB (ABC ATPase). Blue circles represent the nine peptides unique to TytB1, blue squares represent the three peptides unique to TytB2, and orange circles represent the five peptides shared between TytB1 and TytB2. (B) TytC (membrane permease). Four peptides covering residues 107–172 were quantified. TytC1 and TytC2 differ by a single amino acid substitution (V137I), which lies outside the quantified peptides; therefore, the shared peptides are assigned to TytC1 in the proteomic dataset. “O” indicates the outer surface of the ferrosome membrane (lumen-facing), whereas “I” indicates the inner surface (cytoplasm-facing).

**Figure S5.**
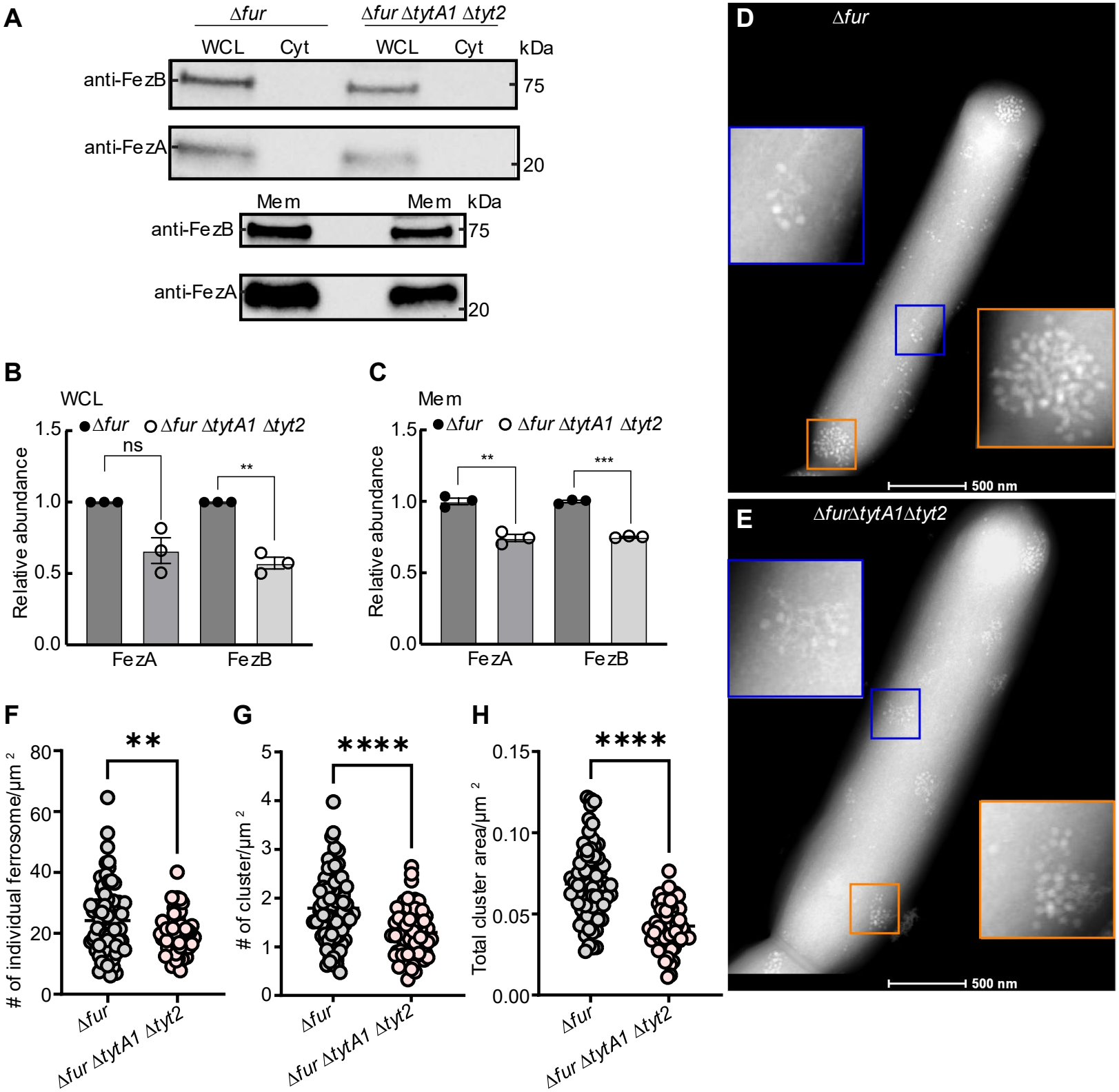
Inactivation of tyrosine ABC transporters alters ferrosome biogenesis. (A–C) Western blot analysis of FezA and FezB in whole-cell lysates (WCL), cytoplasmic fractions (Cyt), and membrane fractions (Mem) from Δ*fur* and Δ*fur* Δ*tytA1* Δ*tyt2* strains. Band intensities were quantified and normalized to total protein loading. Loading controls and uncropped blots are provided in Figure S7. (D–E) Ferrosomes were visualized by scanning transmission electron microscopy (STEM). Representative images of Δ*fur* (D) and Δ*fur* Δ*tytA1* Δ*tyt2* (E) are shown. Numbers of individual ferrosomes (F), ferrosome clusters (G), and total cluster area (H) were quantified per cell and normalized to cell size. Experiments were performed independently at least twice, with similar results. Data are presented as mean ± SD (n = 3). *P* < 0.05 by unpaired two-tailed Student’s *t*-test.

**Figure S6.**
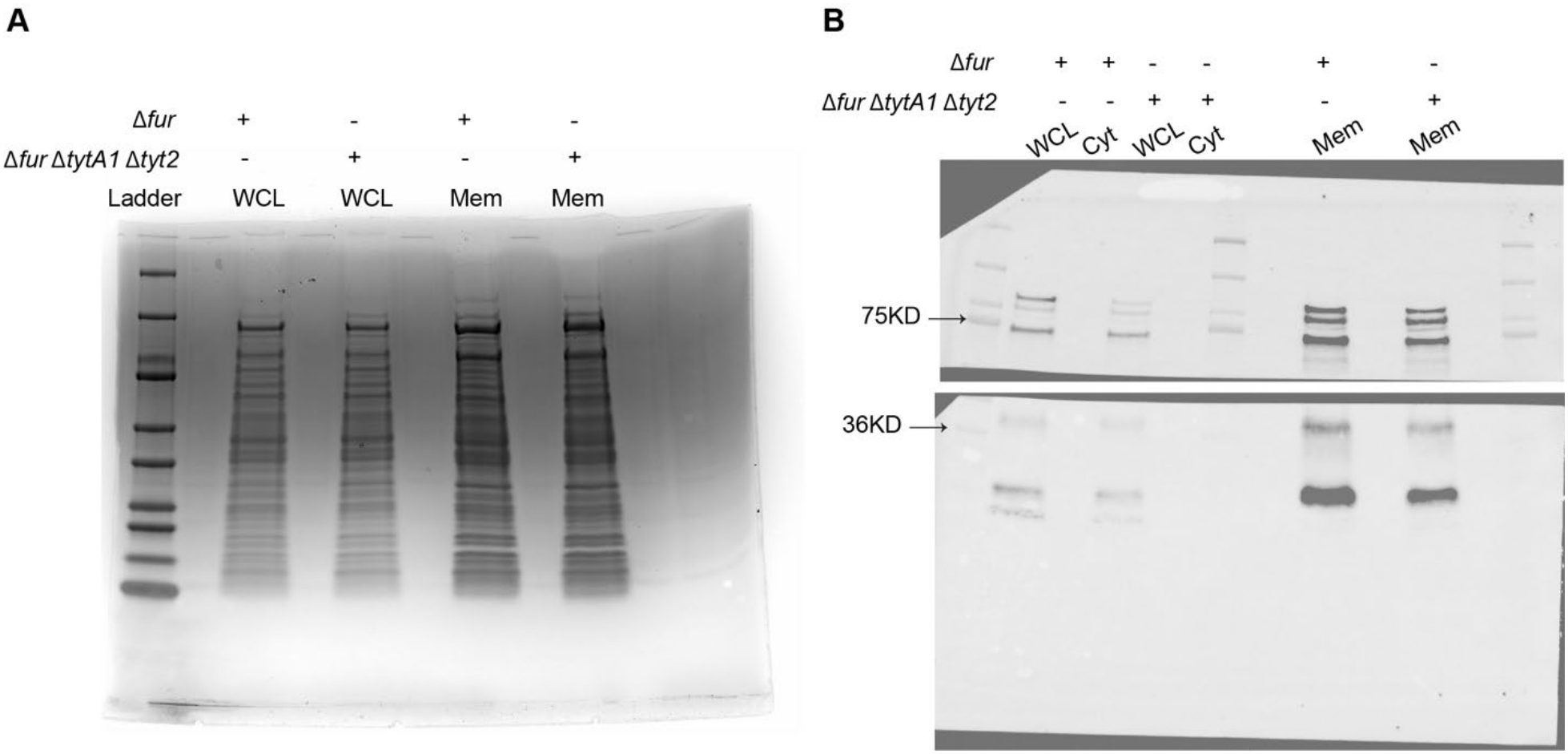
Western blot analysis and loading controls of ferrosome-associated proteins in Δ*fur* and Δ*fur* Δ*tytA1* Δ*tyt2* strains. (A) Coomassie Blue-stained SDS–PAGE gel showing total protein loading in whole-cell lysates (WCL) and membrane fractions (Mem) from Δ*fur* and Δ*fur* Δ*tytA1* Δ*tyt2* strains. (B) Western blot detection of FezA (∼20 kDa) and FezB (∼75 kDa) in whole-cell lysates (WCL), cytoplasmic fractions (Cyt), and membrane fractions (Mem) from the indicated strains.

**Figure S7.**
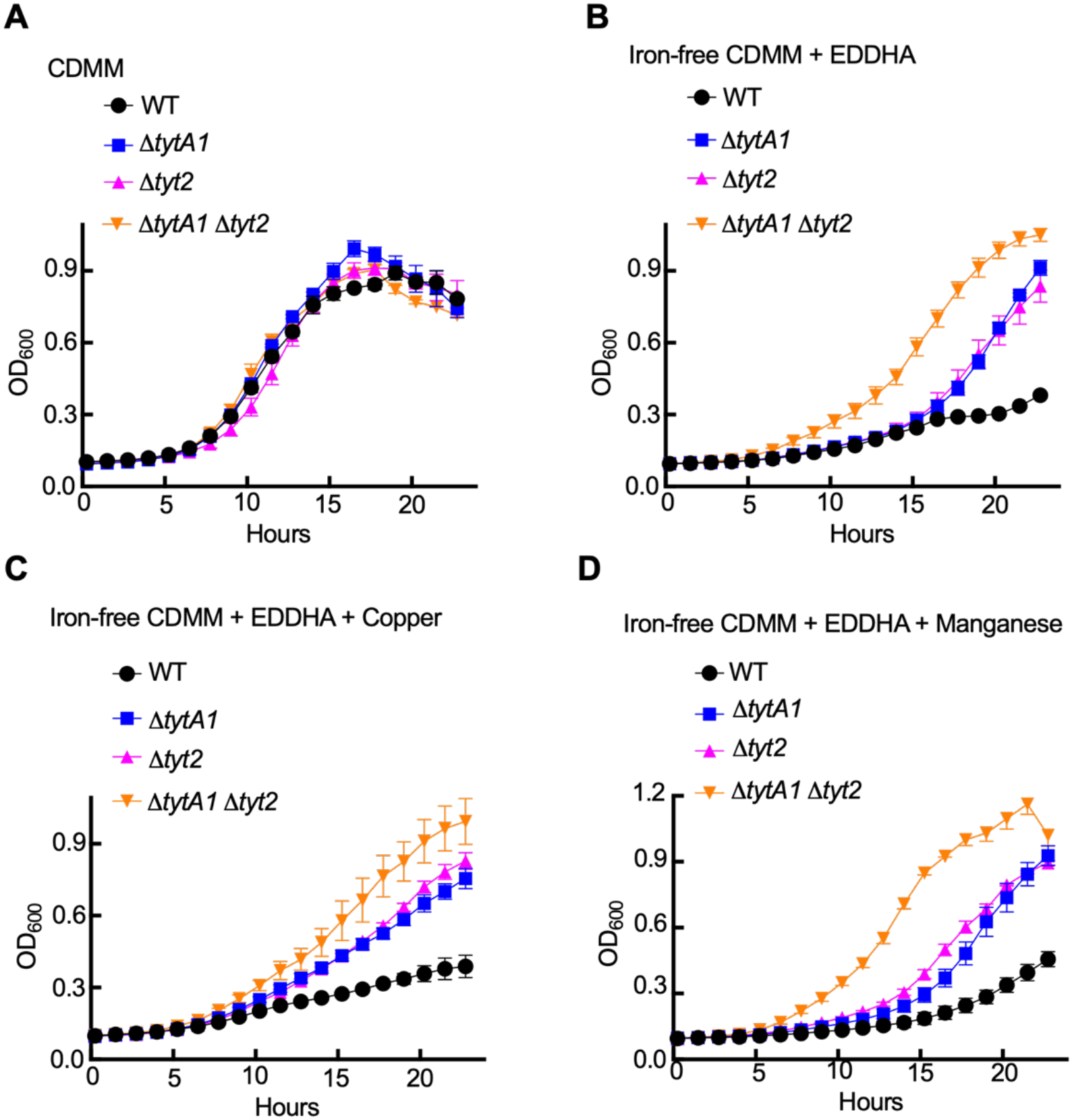
Manganese and copper supplementation does not rescue the growth phenotype of *tytABC* mutants. Growth kinetics of wild-type *C. difficile*, Δ*tytA1*, Δ*tyt2*, and Δ*tytA1* Δ*tyt2* strains in (A) CDMM, (B) CDMM supplemented with 12.5 µM EDDHA, and EDDHA-containing CDMM supplemented with 50 µM (C) MnSO₄ or (D) CuSO₄. Experiments were performed independently at least twice, with similar results. Data are presented as mean ± SD (n = 3). OD₆₀₀, optical density at 600 nm.

**Figure S8.**
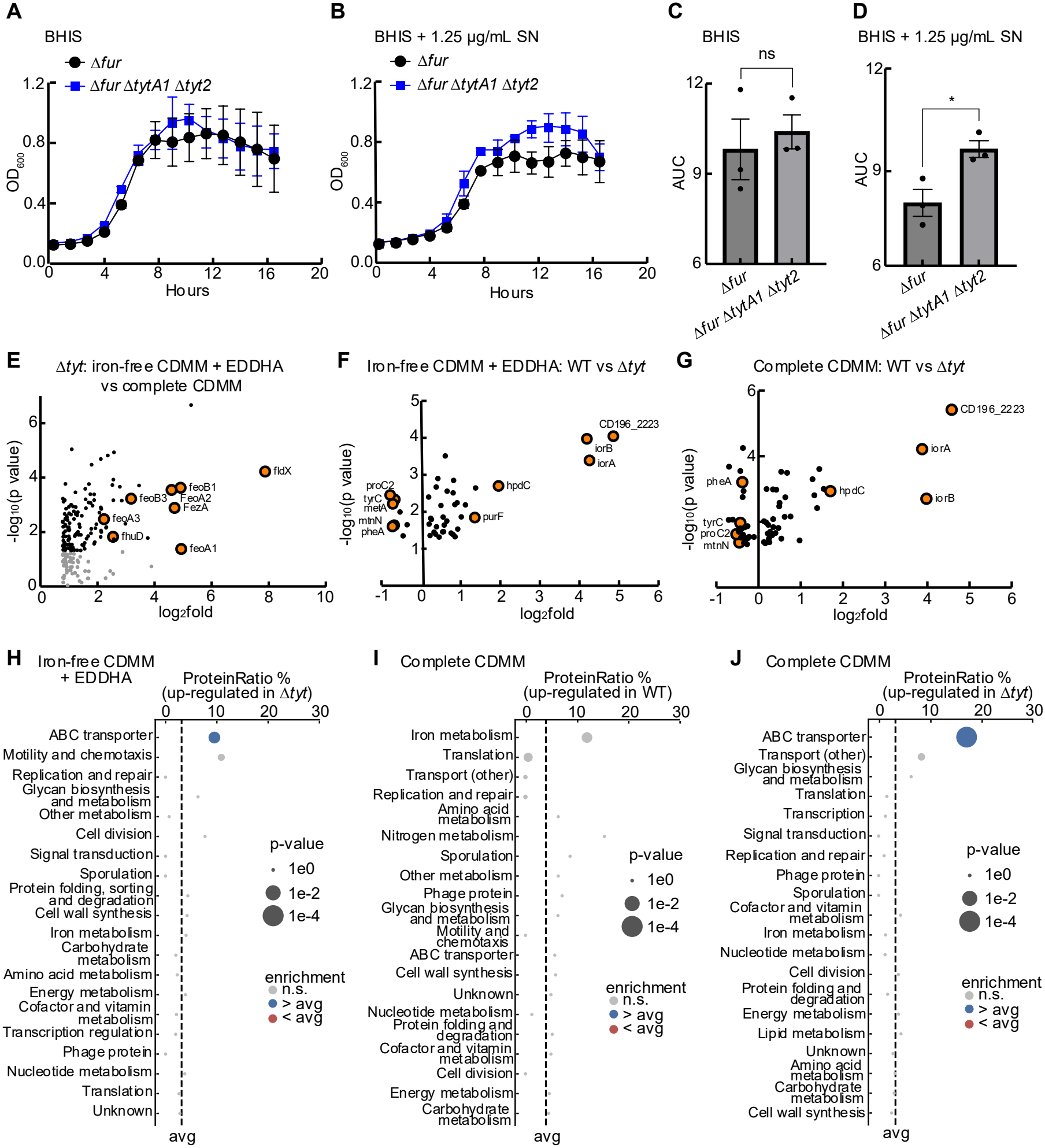
Inactivation of tyrosine transport is associated with an iron-sparing phenotype. Growth kinetics of *C. difficile* Δ*fur* and Δ*fur* Δ*tytA1* Δ*tyt2* strains in (A) BHIS and (B) BHIS supplemented with 1.25 mg/mL streptonigrin (SN). Area under the growth curves (AUCs) for the two strains in BHIS (C) without or (D) with streptonigrin. (E) Volcano plot showing the differential proteomic response of the Δ*tyt* mutant grown in iron-free CDMM supplemented with 12.5 µM EDDHA compared with complete CDMM (containing 10 µM iron). Each point represents the mean log₂ fold change (FC) and mean −log₁₀(*p* value) (n = 3; two-tailed Welch’s *t*-tests). Orange circles indicate selected iron-acquisition and iron-responsive proteins significantly upregulated under iron limitation. Black points indicate *p* < 0.05; gray points indicate *p* ≥ 0.05. Volcano plots showing differential abundance of amino acid metabolism-associated proteins between *C. difficile* WT and Δ*tyt* strains grown in (F) complete CDMM or (G) iron-free CDMM supplemented with 12.5 µM EDDHA. The x-axis represents log₂ fold change in protein abundance (WT relative to Δ*tyt*), and the y-axis represents mean −log₁₀(*p* value). Orange dots highlight ten amino acid metabolism-associated proteins: five more abundant in WT (CD196_2223, IorA, IorB, HpdC, and PurF) and five amino acid biosynthesis enzymes more abundant in Δ*tyt* (TyrC, PheA, MetA, MtnN, and ProC2). The same proteins are highlighted in (F) and (G); PurF and MetA are not significantly differentially abundant in (G). (H) Tyrosine-to-*p*-cresol metabolic pathway in *C. difficile*. Enrichment of manually curated functional categories among proteins significantly more abundant in the Δ*tyt* mutant than in WT under iron-limiting conditions (iron-free CDMM supplemented with 12.5 µM EDDHA). Enrichment of functional categories among proteins significantly more abundant in WT (I) or in the Δ*tyt* mutant (J) grown in complete CDMM. For each category, the x-axis indicates the percentage of quantified proteins showing significant differential abundance (fold change > 1.5 and *p* < 0.05; Welch’s *t*-test). Dot size is proportional to −log₁₀ of the Bonferroni-adjusted *p* value from Fisher’s exact test. Dot color indicates significant enrichment (blue, above the proteome-wide average), significant depletion (red, below the average), or no significant enrichment or depletion (gray). The dashed line indicates the proteome-wide average.

**Figure S9.**
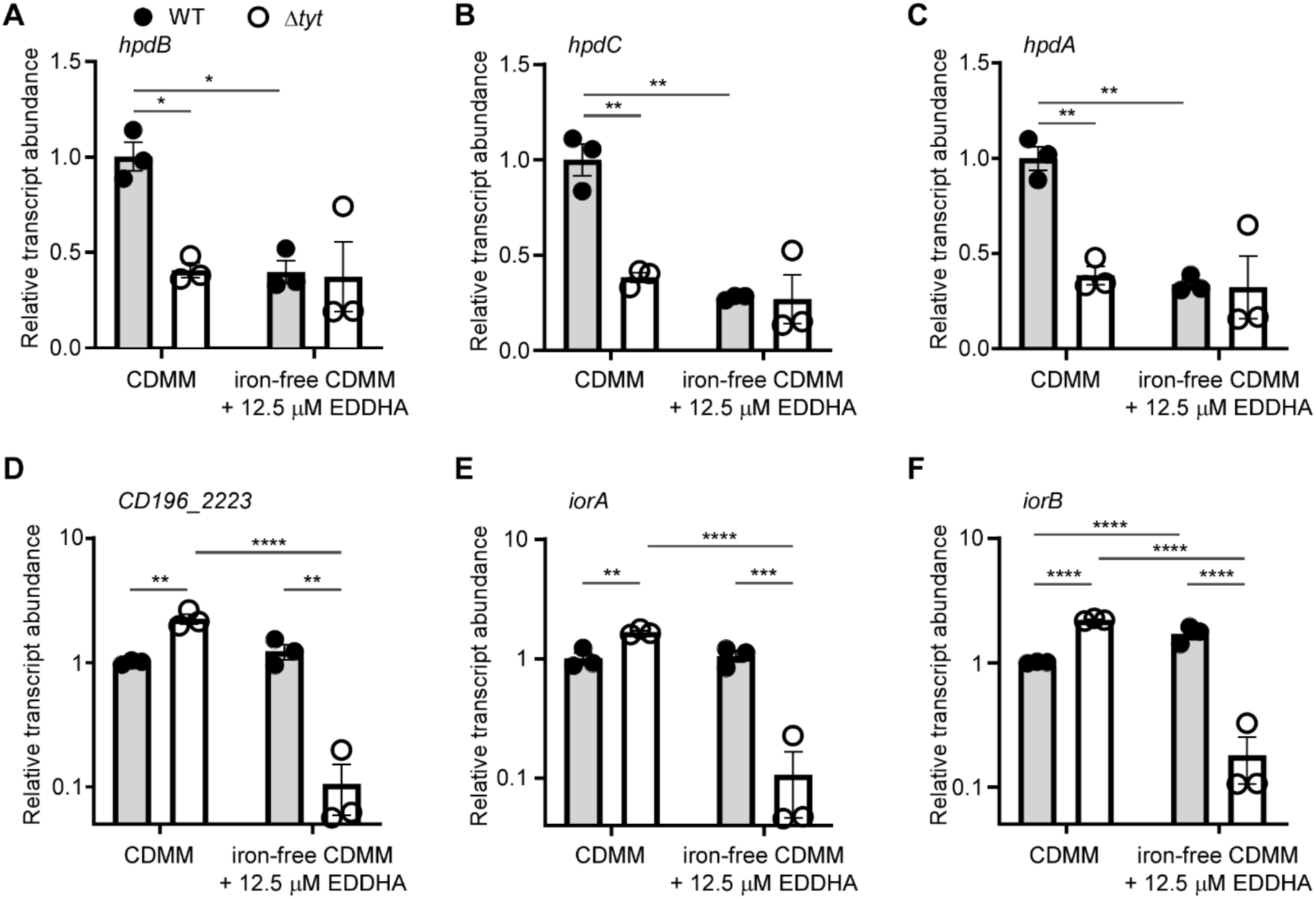
Tyrosine transporter inactivation alters the expression of genes involved in iron-dependent metabolic pathways. (A–F) Relative transcript levels of *hpdBCA*, CD196_2223, and *iorAB* in WT and Δ*tyt* strains grown in chemically defined minimal medium (CDMM) or iron-limited CDMM (iron-free CDMM supplemented with 12.5 μM EDDHA) for 19 h. Transcript levels were quantified by qPCR. Data are presented as mean ± SD (*n* = 3). Statistical significance was determined by two-way ANOVA.

**Figure S10.**
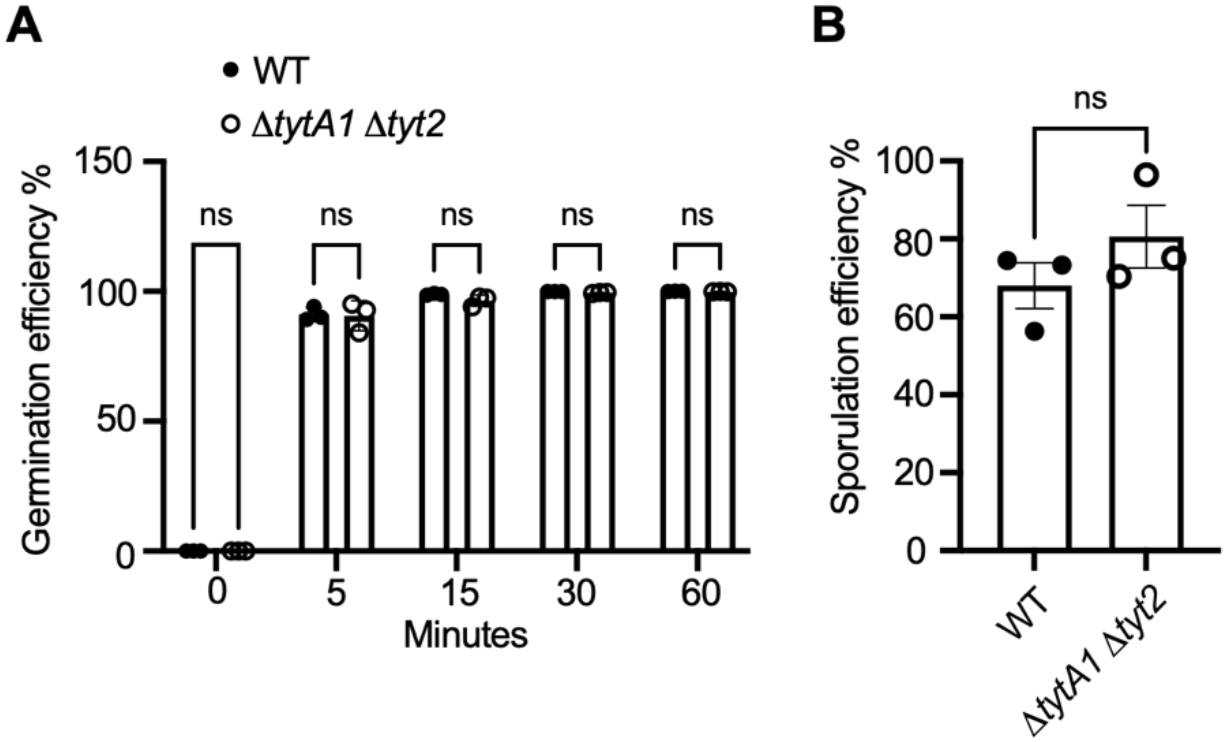
Sporulation and germination efficiencies of WT *C. difficile* and the Δ*tytA1* Δ*tyt2* mutant. (A) Germination efficiency of spores from WT *C. difficile* and the Δ*tytA1* Δ*tyt2* mutant. (B) Sporulation efficiency of the indicated strains. Experiments were performed independently at least twice, with similar results. Data are presented as mean ± SD (n = 3). Statistical analyses were performed using one-way ANOVA (A) or two-tailed *t*-tests (B).

**Figure S11.**
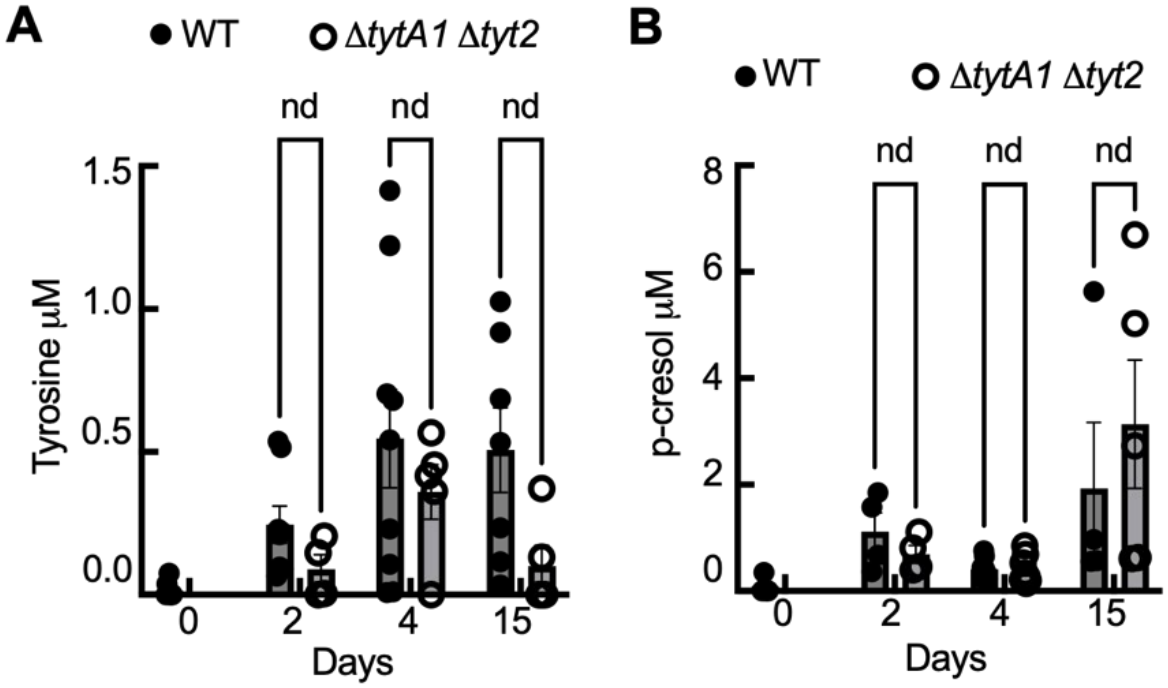
Tyrosine and *p*-cresol quantification in fecal or cecal samples from *C. difficile*-infected mice. (A) Fecal tyrosine concentrations measured by LC–MS and normalized to fecal mass (n = 9–14 mice). (B) Fecal or cecal *p*-cresol concentrations measured by LC–MS and normalized to sample mass (n = 4–18 mice). Data are presented as mean ± SD. Experiments were performed independently twice, with similar results. Statistical analyses were performed using unpaired, two-tailed *t*-tests.

